# Comparative quantification of cellular lipid droplets and lipotoxicity by open source live-cell high-content microscopy analysis (HCMA) in multiple cell lines

**DOI:** 10.64898/2026.12.08.768309

**Authors:** Anna B. Hamacher, Sebastian Hänsch, Greta Bölting, Bengt-F. Belgardt, Stefanie Weidtkamp-Peters, Mathias Beller

## Abstract

Cell organelles known as lipid droplets (LDs) serve as temporary storage of excess lipids and are involved in the etiology of many human diseases. To study the biology of LDs and for phenotypic drug screenings, it is common practice to use cell culture models and supplement exogenous fatty acids (FA). While LD phenotypes are known to differ between cellular systems and treatments with different FAs, no systemic analysis framework suitable to study effects of specific FAs on LDs across cellular systems is available.

Here, we present a workflow based on open-source software to characterize cellular LDs by live-cell high-content microscopy which provides both, spatio-temporal information and fast sample throughput for high comparability. Cell type-independent assays and image analysis workflows were applied to 7 cell lines from different fly (Kc167, S2R+), mouse (MEF) and human (HEp-2, HepG2, LNCaP, U2OS) tissues. Deep learning-based cell segmentation with Cellpose facilitated reliable single-cell analyses. Our methodology was able to distinguish cell lines based on basal LD number, area and spatial arrangement, demonstrating the diverging lipid storage characteristics of cells. We used our high-content microscopy analysis (HCMA) workflow to demonstrate that nucleus-associated LDs occur in all examined mammalian cell lines. Further, we quantified the effect of saturated and unsaturated FAs on LD profiles and lipotoxicity in live cells over time. Our results emphasize the importance of cell line, timing and FA in drug discovery studies, challenge the notion of FA-induced metabolic dysfunction, and provide an inexpensive and open-source workflow for high-throughput LD analysis.

## Introduction

Lipid droplets (LD) are unique organelles used for storing lipids in large quantities. In addition to white adipocytes as specialized lipid storage cells in the adipose tissue, most if not all cell types are able to dynamically generate and deplete lipid droplets, including hepatocytes, myocytes, and immune cells (1). Notably, parameters such as LD number per cell, size, intracellular localization and shape are known to differ between cell types, suggesting that metabolism of LD and LD lipids is cell-type dependent. Lipid metabolism is essential for human health; chronic positive energy balance in the development of obesity causes massive expansion of adipocytes and enlargement of LDs. Due to a limited expansion capacity as well as insulin resistance, eventually, lipid spillover into the circulation will cause lipid deposition in other tissues and cell types, including hepatocytes, which in turn causes Metabolic Dysfunction-associated Steatotic Liver Disease (MASLD), insulin resistance, and drives development of type 2 diabetes (T2D) (2). Notably, toxic bioactive lipid intermediates can also be sequestered in LDs, demonstrating that LDs have diverse functions beyond triglyceride (TG) storage (3, 4). Moreover, LDs are crucial for immune cell function (5), whereas viruses also target LDs for particle assembly (1). Finally, several mutations in genes encoding LD-associated proteins have been linked to congenital diseases, often characterized by severe neuronal and/ or muscle pathologies (6). Due to their importance for human health, LD biology is often studied in cell culture, and LD enlargement is stimulated with fatty acids (FA), such as palmitic acid (PA) or Oleic Acid (OA). There is clear evidence that even the same FA can have opposite effects on LD size, metabolism and cellular function, dependent on e.g. treatment duration and the cell type being studied (7, 8), as well as the specific FA diluent (9), although the underlying mechanisms are poorly understood. Unfortunately, a key limitation of assessing LD characteristics is the ability to perform HCMA in a systematic and automated manner, allowing to robustly compare the effects of multiple FAs, small molecules or genetic interventions on LD parameters in multiple cell lines and cell types in parallel. To overcome this limitation, we set out to generate a workflow based on open-source software to characterize cellular LDs by live-cell HCM providing both spatio-temporal information and fast sample throughput for high comparability.

## Material and Methods

### Cell culture and treatments

HEp-2 (ATCC #CCL-23), HepG2 (ATCC #HB-8065), Kc167 (10), LNCaP (ATCC #CRL-1740), MEF (immortalized as reported (11)), S2R+ (12, 13), and U-2 OS (14) were cultured in the respective recommended medium (mammalian cells in DMEM high-glucose with 10% FBS except HEpG2, which were cultured in DMEM low-glucose and LNCaP in RPMI-1640; fly cells were cultured in Schneider’s Drosophila medium with 10% FCS; exact media compositions available upon request). Cell counting was performed using an automated cell counter (LUNA).

### 3-day lipid storage assay

Three 96-well microplates (Cell Carrier Ultra, PerkinElmer; now renamed to Phenoplate, Revvity) were seeded at the same time using an electronic multichannel pipet (100 µL cell suspension per well) and examined on three consecutive days (day 1 = incubation of 21 to 24 h, day 2 = incubation of 44 to 48 h, day 3 = incubation of 70 to 74 h). Edge wells and inter-well space were filled with 100 μl of DPBS to reduce edge effects and to improve overall temperature distribution across each plate. Fatty acids (all Sigma) were prepared in serum-reduced medium (5 % FBS) from ethanol stocks and 50 μl of each FA solution was pipetted into the corresponding well in biological triplicates. Solvent controls (EtOH 0.2 %) were spread across the plate to cover variations in well position and imaging time. Plates were placed in corresponding incubators (25 °C for fly cells; 37 °C, 5 % CO2, humidified for mammalian cell lines). Seeding cell numbers were as follows: HEp-2 (1.2×10^4^), HepG2 (1.6×10^4^), Kc167 (5×10^4^), LNCaP (1.9×10^4^), MEF (1.2×10^4^), S2R+ (5×10^4^), U-2 OS (1.2×10^4^). For live imaging, a staining solution was prepared in pre-warmed, serum-reduced medium (5 % FBS, 10 mM HEPES in case of mammalian cells) to label DNA (Hoechst33342, 5 µg/ml, Sigma), lipids (BODIPY493/503, 1 µg/ml, Invitrogen) and mitochondrial membrane potential (TMRE, 150 nM, Invitrogen). After removal of 70 µl medium, 70 μl of staining solution was added to each well and incubated for 30 min (fly cells) or 25 min (mammalian cells) before live cell imaging started. Imaging was performed with the high-content screening system Operetta CLS (Revvity) and took 15 min (fly cells) or 22 min (mammalian cells).

After live imaging, cells were fixed using a 4% PFA solution, sealed with aluminium foil and stored at 4°C.

### Early lipid droplet formation assay

Cells were seeded in a 96-well microplate (Cell Carrier Ultra, PerkinElmer). Lipid droplet formation was induced by fatty acid addition shortly before time lapsed live cell imaging started. Imaging was performed with the high-content screening system Operetta CLS (Revvity) for a duration of 16 to 18 hours. Cell number per well was increased by 20% to 50% (compared to 3-day lipid storage assay) to increase the number of captured cells per field. In detail, edge wells and inter-well space were filled with 100 μl of DPBS. The following procedure differed between fly and mammalian cells. For fly cell lines, the fatty acid solutions were prepared in serum-reduced medium (5 % FBS) from ethanol stocks straight away. Then, 50 μl of each FA solution was pipetted into the corresponding wells in biological triplicates. The cells were immediately diluted with the corresponding pre-warmed, serum-reduced medium (final FBS concentration of 5 %), which contained the dye BODIPY493/503 (final concentration 1 µg/ml) to label lipids, and seeded using an electronic multichannel pipet. Then, the plate was centrifuged for 2 min at 800 RPM and the cells were acclimatized in the microscope for 5 to 10 min. Imaging was started latest 30 min after cell seeding. The mammalian cell lines were seeded one day before the experiment to adhere to the well bottom. These cells were seeded in 100 μl medium (10 % FBS, 10 mM HEPES) per well. The next day, immediately before imaging, fatty acid solutions were prepared from ethanol stock (in appropriate medium, 5 % FBS). Then, 70 μl of medium was removed per well with a multichannel pipette. Subsequently, 30 μl of a pre-warmed, serum-free medium solution containing BODIPY493/503 (final concentration 1 µg/ml) and HEPES (final concentration 10 mM) were added to each well. At last, 60 μl of each prewarmed fatty acid solution were pipetted one by one starting with controls, then followed by SA, PA, low concentrations of LA, OA and OA/ PA-mixture, and last, high concentrations of LA, OA and OA/ PA-mixture. This pipetting procedure took between 5 to 10 min and resulted in a total volume of 120 μl medium per well. Cells were acclimatized and warmed up for 5 min before live cell imaging started. In case of mammalian cells, the microscope was heated up to 37 °C beforehand and CO2 (5 %) was available during the whole image acquisition. After the imaging period of 16 to 18 hours, the plate was additionally stained with Hoechst33342 and TMRE, following the same staining, imaging and fixation procedure described in the 3-day lipid storage assay (see above).

### Label-free cell viability assay

Cells were seeded label-free in a 96-well microplate (Cell Carrier Ultra, PerkinElmer). Lipid droplet formation was induced by fatty acid addition shortly before time lapsed live cell imaging started for a total duration of 64 to 70 hours. The samples were prepared in the same manner as described for the early lipid droplet formation assay, except that BODIPY493/503 was omitted. Here, HEp-2 cells were seeded like fly cells at the day of the experiment. After the imaging period, the plate was additionally stained with Hoechst33342, BODIPY493/503 and TMRE, following the same staining, imaging and fixation procedure described in the 3-day lipid storage assay (see above).

### Image acquisition

Most parts of this study were performed at the filter-based Operetta CLS high-content screening system (Revvity). Images were acquired with software Harmony 4.8 (Revvity, 2018) and saved as tiff-files. All images were captured with a Zeiss EC Plan-Neofluar 40x air objective (NA 0.75) and binning set to 1. Except for the label-free cell viability assay with mammalian cells, all images were acquired in confocal mode. Exposure times and power settings were kept equal between experiments and most cell lines (only slight increase in exposure time of BODIPY493/503 for fly cells). Filter settings were: blue (excitation/EX 355-385 nm, emission/EM 430-500 nm) for Hoechst33342; green (EX 460-490 nm, EM 500-550 nm) for BODIPY493/503; red (EX 530-560 nm, EM 570-650 nm) for TMRE; brightfield (transmission 740 nm, EM 655-760 nm); digital phase contrast (DPC, transmission 740 nm, EM 655-760 nm). The distribution of captured fields within a well was set once at the beginning of an assay and then repeated for all plates and cell lines. The chosen fields were randomly selected, separated from each other and the well border, and covered different well regions. All pipetting steps were performed on the left border of the well, and all imaging fields were selected in the right half of the well to reduce perturbations in cell numbers due to washing effects. For mammalian cell lines, more fields were captured than for fly cells to compensate for the relatively low number of cells per field compared to fly cell lines.

Two z-planes were captured (where possible) to compensate for slight irregularities in thickness of the microplate bottom across one field. These planes were later processed as maximum intensity projections (MIP). In addition, living Kc167 cells were examined at a Spinning Disc microscope (Axio Observer.Z1 / 7, Zeiss) equipped with a 63x/1.46 Oil alpha Plan Apochromat objective lens. Label-free time-lapse microscopy images were acquired with ZEN Blue 2.6 (2018, Carl Zeiss Microscopy) and saved as CZI-files. Transmitted light was captured at a frame rate of one image per second on a single plane for several minutes up to four hours. Furthermore, fixed S2R+ cells were examined at a Zeiss LSM 710, AxioObserver microscope system equipped with a 63x/1.40 Oil Plan Apochromat DIC M27 objective lens for their different LD phenotypes depending on the supplemented fatty acid. The images were acquired with ZEN Black 2.3 SP1 FP3 (2015, Carl Zeiss Microscopy) and saved as CZI-files. Nine random positions were captured for each examined well of a 96-well microplate as z-stacks of 7-26 slices (distance 0.37 μm) depending on the height of observed lipid droplets. For excitation, a 405 nm diode laser was used for Hoechst33342 (detection range 410-484 nm) and a 488 nm Argon laser for BODIPY493/503 (detection range 504-548 nm). Last, exemplary fixed mammalian cells were examined using a Leica STELLARIS 8 confocal laser scanning microscope equipped with a HC PL APO 40x/1.10 Water motor corrected objective lens for localization of nucleus-associated LDs. Randomly selected cells in which LDs overlapped with the nuclear region were captured as z-stacks covering the full nuclear region using Leica LAS X software (4.9.2.31016). The number of optical sections was twice the system’s recommended optimal step size to achieve oversampling. For excitation, a 405 nm solid-state laser was used for Hoechst33342 (detection range 430-490 nm) and a whitelight laser tuned to 488 nm for BODIPY493/503 (detection range 493-550 nm). Images were acquired with a pixel size of 58.53×58.53 nm. Following acquisition, raw z-stacks were processed using Leica LIGHTNING deconvolution mode (strategy: adaptive, default settings). Files were saved in lif-format for downstream analysis.

### Image quantification

A flatfield correction (FFC) was applied to Operetta CLS fluorescence images to assure an even illumination of the field for object segmentation and thresholding. The FFC profiles were calculated by the Harmony software on the acquired images. Maximum intensity projections (in case of multiple z-planes) of the FFC corrected images were exported as raw images (16-bit tiff-files). Raw images were subsequently imported into CellProfiler and cell specific parameters were determined by segmentation of individual channels using custom analysis pipelines per assay.

Cell segmentation was performed with the CellProfiler plugin “RunCellpose” based on the Cellpose segmentation algorithm on either DPC images (fly cells) or pre-processed TMRE images (mammalian cells). Algorithm parameters (esp. expected object diameter) were adjusted to each cell line and density. Cells touching the border of the image were excluded from the analysis (on average 7 % of fly cells and 23 % of mammalian cells). In case of label-free experiments with mammalian cells, Ilastik was trained to distinguish cell areas from background. The generated cell area masks were subsequently imported into CellProfiler to calculate the confluency based on brightfield images. Nuclei segmentation was either achieved by global Minimum Cross-Entropy thresholding (fly cells) or Cellpose segmentation of the Hoechst33342 channel with the “RunCellpose” plugin (mammalian cells).

Lipid droplets were identified in subpopulations by processing and segmentation of the captured BODIPY493/503 channel. First, clusters of LDs were identified by regular global Minimum Cross-Entropy thresholding. Second, individual small and medium sized LDs were identified by speckle enhancement (using white tophat filter) followed by adaptive Otsu thresholding. Third, local maxima from single LDs were used as seeds for the “IdentifySecondaryObjects” module to improve the identification of individual lipid droplets within clusters. To ensure that large lipid droplets (spherical diameter ≥1.5 μm) were not lost, they were identified separately by global Minimum Cross-Entropy thresholding and merged into the object data set (using the “CombineObjects” module). These LDs were usually well distinguishable due to their increased size, higher intensity and roundness (detected by Zernike feature 0-0). This procedure allowed a robust identification of clusters and different LD sizes at the same time and was applied to fly cells as well as mammalian cells.

Mitochondria were segmented by neurite enhancement of the TMRE channel followed by global Minimum Cross-Entropy thresholding. The results of the CellProfiler analyses were saved as CSV-files and in some cases additionally as an SQLite database for use with CellProfiler Analyst. Individual images with heavy debris, focus failures or other major issues that prevented reasonable image analysis, were excluded from the data processing. Overall, two or less images per microplate were excluded, except for LNCaP cells after two days (7 of 360 images) and MEF cells after one day of incubation (3 of 360 images excluded). In addition, individual cells were excluded from the single cell analyses, if large cells were detected by the Cellpose segmentation algorithm, that were not actually present to reduce misleading noise in the data. This mis-segmentation was mainly observed when small debris (e.g., from dead cells) was captured in an image and may result from associated irregular intensities. Dead cells were identified by low mean TMRE intensity per cell and/or significantly altered nucleus area per cell area ratios (as observed in apoptotic bodies). Such cells were excluded from the single cell analyses where reasonable. The CellProfiler pipelines and related data processing scripts (KNIME workflows, Jupyter Notebooks) will be available at https://github.com/abhamacher/HCMA_LipidDroplets after publication.

### Data processing and visualization

The CellProfiler image analysis output data were processed using KNIME Analytics Platform to merge the plate layout information, to aggregate data per cell and per well, to normalize data and to evaluate first results. Afterwards, the data were processed in Python (Jupyter Notebook). The python packages numpy, pandas, plotly, seaborn (incl. clustermap) and scikit-learn were used for data processing, clustering, statistics and visualization. Furthermore, CellProfiler Analyst was used to classify LD phenotypes in S2R+ cells by supervised machine learning. To accomplish this, 40 representative objects were selected per defined class and trained using random forest classifier (RFC). In addition, the captured fluorescence images were imported into the image managing platform OMERO. Important information about the sample preparation or imaging method were processed within the KNIME workflow and added as key-value pairs or tags to individual images, wells or plates via an automated CSV-file import script provided by the OME team (publicly available at https://github.com/ome/omero-scripts). OMERO.figure was subsequently used to create panels of the captured images. To visualize nucleus-associated LDs, Imaris (Oxford Instruments) was used for 3D views of deconvolved confocal image z-stacks.

### Software

The following software packages were used: Cellpose (15) (version 0.6.5); CellProfiler (16) (v4.2.1); CellProfiler Analyst (17) (v3.0.4); Harmony (v4.8, Revvity); Ilastik (18) (v1.3.3post3); Imaris (v. 9.1.2, Oxford Instruments); KNIME Analytics Platform (19) (v4.5.1) including KNIME HCS Tools; OMERO.figure (part of the OMERO web application (20)) (v4.4.3); Zen Black (Carl Zeiss Microscopy, v2.3 SP1 FP3); Zen Blue (Carl Zeiss Microscopy, v2.6). Python (v3.8) was used for data processing, clustering and visualization using the following packages: jupyter notebook (21), numpy (22) (v1.20.3), matplotlib (23) (v3.5.0), pandas (v1.3.4), plotly (24) (v5.4.0), scikit-learn (25) (v1.0.1), scipy (26) (v1.7.3), seaborn (27) (v0.11.2).

### Statistical Analysis

All individual images or cells were analyzed from multiple fields per well of typically biological triplicates. The number of fields vary from three to six between experiments. Independent groups t-test was examined with equal variances not assumed and confidence interval 95% either with software KNIME Analytics Platform or python package scipy. In all panels, asterisks (*) denote statistical significance: *p-value ≤ 0.05, ** ≤ 0.01, *** ≤ 0.001 compared with control.

### Data availability

Raw imaging files and all other information necessary for reproduction of this workflow are available upon reasonable request.

## Results

For characterization and comparison of cellular lipid droplet phenotypes, we developed the three key assays 3-day lipid storage, early lipid droplet formation and label-free cell viability based on live-cell high-content microscopy. In order to adequately depict the diversity of LD phenotypes and to allow comparison between species, these assays were applied to cell lines from three different species that cover differences in size, morphology, cell density and adherence type during culture (Fig. 1A), and were previously associated with a variety of lipid metabolism and LD phenotypes, are widely used in chemical or genetic screens for LD and adipocyte biology, or are directly linked to metabolic disease (28–33). In detail, we used the human cell lines HepG2 (hepatocellular carcinoma, growing in clumps, with branched lanes, mainstay in steatosis research), HEp-2 (Human Epithelial, derived via HeLa cell contamination, confluent monolayers), LNCaP (prostate cancer, growing in elongated and cross-linked structures) and U-2 OS (osteocarcinoma, confluent monolayer, sharing precursor with adipocytes). Two cell lines were derived from flies, both of which have been used in LD screens, namely Kc167 (embryonic, loosely before clustering), and S2R+ (embryonic, loosely before clustering). Lastly, we also used mouse embryonic fibroblasts (MEF, confluent monolayer, can undergo adipogenic differentiation).

**Figure 1:**
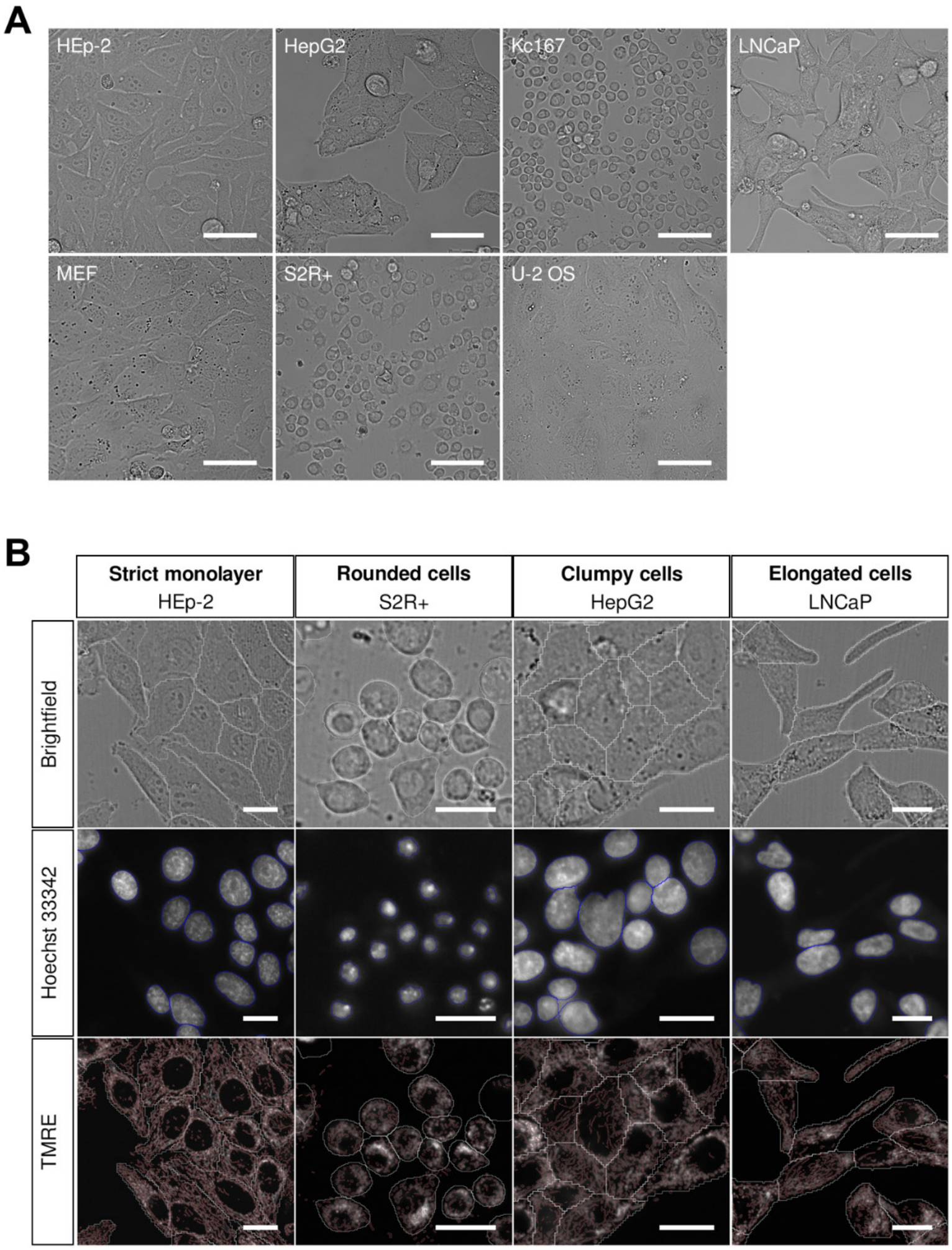
Automated cell detection and feature quantification in diverse cell lines from three species. **A**, Representative brightfield images of all examined cell lines to illustrate morphology of untreated cells. Scale bar = 50 μm. **B,** Four examples of cell (top row/ brightfield, light-gray outline), nucleus (middle row/ Hoechst33342, blue outline) and mitochondrial (bottom row/ TMRE, dark-red outline) segmentation from HEp-2, S2R+, HepG2 and LNCaP cells. The applied Cellpose algorithm allowed a robust segmentation of cells with various morphology and size. In addition, it provided a reliable segmentation of mammalian nuclei, even when clumped up. Mitochondrial segmentation was achieved with built-in features from CellProfiler based on the TMRE signal. Scale bar = 20 μm.

### Generation of a standardized HCMA workflow suitable for diverse cell types

All investigated cell types were seeded in the same 96-well microplates and acquired with nearly identical settings on an automated microscopy system (Operetta CLS, Revvity). Live cell imaging was performed using triple staining with Hoechst33342 for nuclei, BODIPY493/503 for LD (34), and TMRE for mitochondrial membrane potential and mitochondrial mass(35). After image acquisition, a common HCMA workflow for image analysis and data processing was established (for overview, see Suppl. Fig. 1A). First, a flat-field correction was performed to compensate for instrument-related irregularities in illumination for intensity-based thresholding. Afterwards, image analysis was performed using a common CellProfiler pipeline, which was slightly adapted to the characteristics of the respective cell line (e.g., average cell size) as well as to the signal intensity of the respective staining (e.g., threshold parameter). The introduction of cell and nucleus segmentation by applying deep learning-based algorithm Cellpose considerably improved the segmentation result in comparison to former thresholding-based segmentation. Additionally, it is mostly independent of intensity variations between different plates, resulting in less need for adjustments between individual runs and better comparability of results. Segmentation of mitochondria and lipid droplets, on the other hand, was performed using a customized combination of built-in features of CellProfiler. For the comprehensive analysis of lipid droplets, it was necessary to establish a segmentation and feature extraction that supports a wide variety of lipid droplets across all studied cell lines. The goal of the HCMA assay was not only to determine the lipid droplet area, but also to determine the number, size and clustering ability (neighboring parameters) to allow an adequate characterization of the respective phenotype. For this aim, different subpopulations of LDs were identified and combined (see below), which allowed a reasonable detection of individual LDs and LD clusters (Suppl. Fig. 1B), without over-segmenting huge LDs.

After segmentation and feature extraction, the data were processed using KNIME Analytics Platform. Here, we generated a single-cell analysis through stepwise object aggregation and automation of further processing steps. Subsequently, this pre-processed data was exported for use in Python via Jupyter notebook to apply dimensionality reduction, clustering and visualization methods, as well as statistical analyses. In addition, parts of the image metadata were exported within the KNIME workflow (e.g., sample information per well) to annotate the image data stored in the image management platform OMERO via an automated CSV-file import script. In combination with publishing the image analysis and data processing workflows on GitHub, this allows transparency to find, reproduce or reuse image data, in line with FAIR data principles (findability, accessibility, interoperability and reusability)(36). This is essential for such large data sets as produced during HCMA studies.

### Comparative analysis of LDs of various sizes across 7 cell lines and treatment with 4 lipids

We used our HCMA workflow to analyze seven cell lines for their lipid droplet phenotype by live microscopy. To accomplish this, intracellular LD formation was induced by addition of chemically different fatty acids at multiple commonly used concentrations (50/100/200/400 µM), including the saturated FA Palmitic Acid (C16:0, PA), Stearic Acid (C18:0, SA), the mono-unsaturated Oleic Acid (18:1, OA), the essential unsaturated FA Linoleic Acid (C18:2, LA), as well as a 1:1 mixture of OA/PA-mixture (OP, 200 or 400 µM) to the respective cell culture medium and incubation for 1, 2 or 3 days. All cell lines accumulated lipid droplets in a dose-dependent manner and could readily be distinguished from the respective control of unfed cells (Fig. 2A). Even without computational image analysis, the LD phenotype could be qualitatively described by visual inspection based on the four characteristics: size uniformity, size range, clustering ability and basal lipid storage (Fig. 2A). Although originating from different organisms and tissues, some cell lines shared common characteristics. For example, LNCaP and S2R+ cells showed a strong clustering of LDs with almost repetitive patterns (e.g., cap-shaped LD clusters in S2R+ cells), whereas Kc167 cells in particular showed mostly dispersed LDs. In addition, Kc167 cells, despite being the smallest cells, showed prominent, large lipid droplets, competing in size with the human cell line HepG2, which is capable of storing large amounts of lipid droplets of widely varying sizes (Fig. 2A,B). Along with this, HepG2 cells had the highest basal lipid storage, followed by LNCaP and U-2 OS cells. Most other cell lines had a much lower basal lipid storage or almost none, which was assessed by the control samples without FA supplementation to induce LD formation. It was also noticeable that not all cell lines exhibited different lipid droplet sizes. In particular, HEp-2 and LNCaP cells showed uniformly sized lipid droplets, even in an extreme fatty acid overloading scenario (Fig. 2B). MEF cells, on the other hand, exhibited a slight variation in LD size, but still did not show a dramatic increase in LD size even under fatty acid overloading conditions (Fig. 2B). Instead, they filled up their entire cytoplasm with similarly sized lipid droplets. Interestingly, substantial FA overloading and concomitant massive LD formation was possible in all examined cell lines, although none of these cell lines are adipocytes. With moderate FA feeding, LDs from HEp-2, U-2 OS and MEF cells did not cluster as much as in the other mammalian cell lines. Both HEp-2 and U-2 OS cells exhibited a mixture of clustered and dispersed LDs, with dispersed LDs appearing to predominate without following a particular spatial pattern. In MEF cells, LDs appeared to be mostly neither densely clustered nor dispersed. They rather formed unique structured spatial arrangements of lattice-like LD networks, and sometimes formed unusual patterns, which we have referred to as “LD chains” (Suppl. Fig. 2).

**Figure 2:**
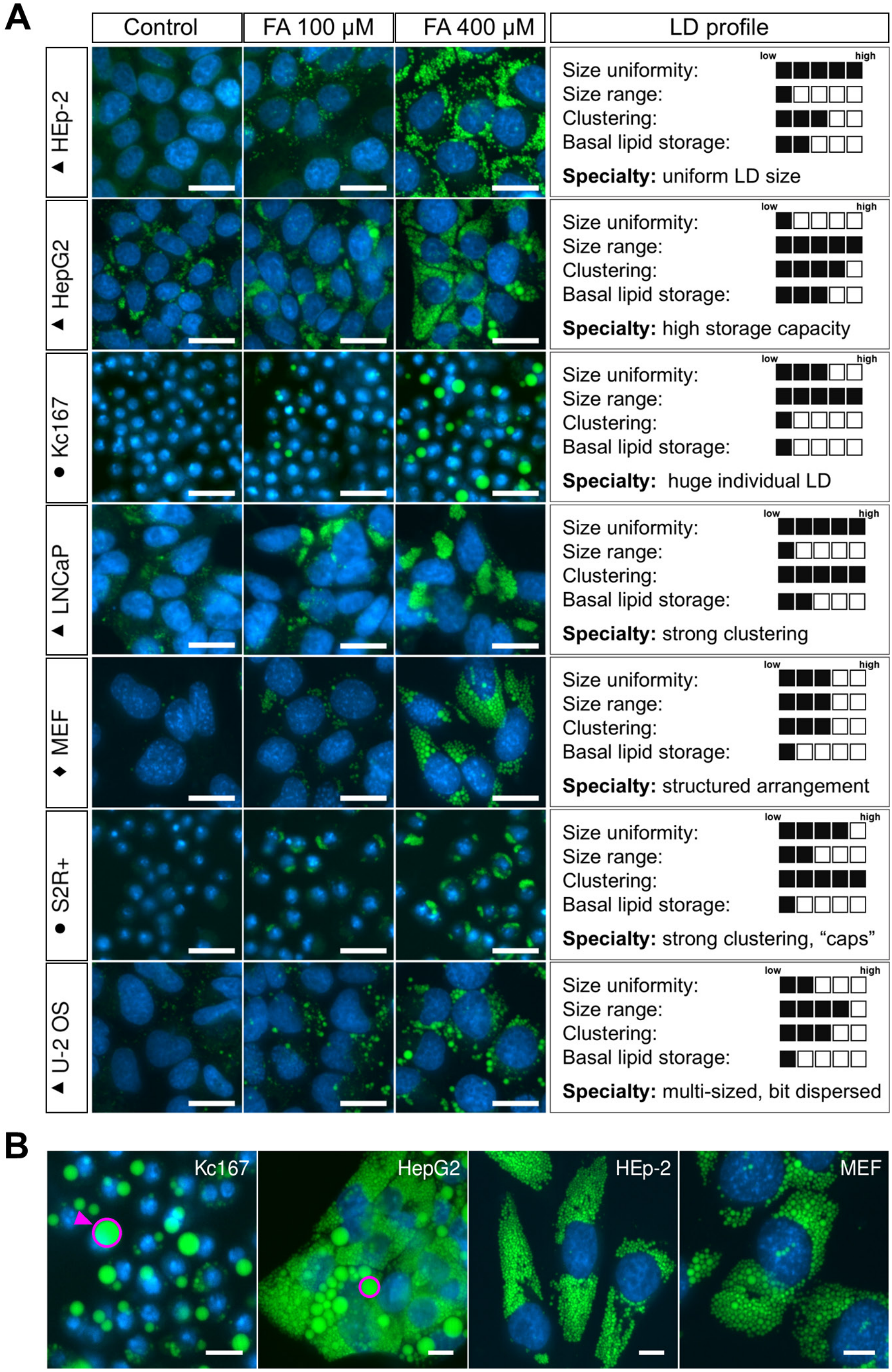
LD characteristics in diverse cell lines from three species. **A**, Example fluorescence micrographs of all examined cell lines showing nucleus (blue, Hoechst33342) and LDs (green, BODIPY493/503) of typical control (-FA, +EtOH 0.2 %), low-fat (OA 100 µM) and high-fat (OA 400 µM) after three days of incubation. Exceptions are Hep-2 and HepG2 (high-fat cells from PA 400 µM), LNCaP (high-fat cells from SA 400 µM), S2R+ (high-fat cells after two days of incubation). The cell lines originated from human (triangle), mouse (square) and fly (circle) tissues. Scale bar = 20 µm. In addition, the representative LD profile based on qualitative visual inspection was described by four main characteristics (size uniformity, size range, clustering ability, basal lipid storage), which were rated in five levels from low to high). **B**, FA overloading phenotypes. During FA overloading Drosophila Kc167 cells exhibited one or more large lipid droplets, especially compared to their relatively small cell size of typically 60-80 μm². The magenta-labelled LD had a diameter of approx. 7.2 μm. Similar sized lipid droplets were found in human HepG2 cells, whose cytoplasm was completely filled with LDs upon FA overloading. Even non-adipocyte and non-hepatic cell lines, such as HEp-2 and undifferentiated MEF, accumulated large amounts of LDs during fatty acid overloading. In contrast to Kc167 or HepG2 cells, these lipid droplets rather increased in number than in size. Lipid droplets were labelled by BODIPY493/503 (green) and nuclei by Hoechst33342 (blue). Scale bar = 10 μm.

### Differentiation of phenotypes based on HCMA lipid droplet data

Features extracted by image analysis and related to the four main characteristics of the LD phenotype (size uniformity, size range, clustering ability, basal lipid storage) were then analyzed to validate the qualitative visual inspection. Thirteen informative LD features were selected, mostly values normalized to cell size (e.g., mean LD area per cell area, mean number of LDs per cell area) to facilitate the comparison of data from different cell types. These features could be used to quantitatively distinguish the cell lines examined independent of their cellular morphology (Fig. 3A). This quantification revealed that the LD phenotype similarity was generally higher within a cell line or organism than between different cell lines with the same incubation period. In addition, it illustrated that certain features could be used to uniquely identify and distinguish between cell lines even without prior plate normalization. Interestingly, although profile similarity was compared based on cell data with OA feeding, the basal lipid storage was sufficient to separate the cell lines from each other at all three study time points (Fig. 3B). This quantification confirmed that HepG2 cells had the highest basal storage, followed by LNCaP and U-2 OS, and hence validated our qualitative visual inspection. Yet the number and/ or size of lipid droplets increased slightly in most other cell lines when cultured for 1, 2 or 3 days, even without FA addition to the cell culture medium. Only MEF cells were an exception with slightly decreasing mean LD numbers over time without FA addition, indicating differences in lipid metabolism. Overall, the seven cell lines studied showed significant differences in the lipid droplet phenotype but also common features, raising the question when these differences become apparent during FA addition.

**Figure 3:**
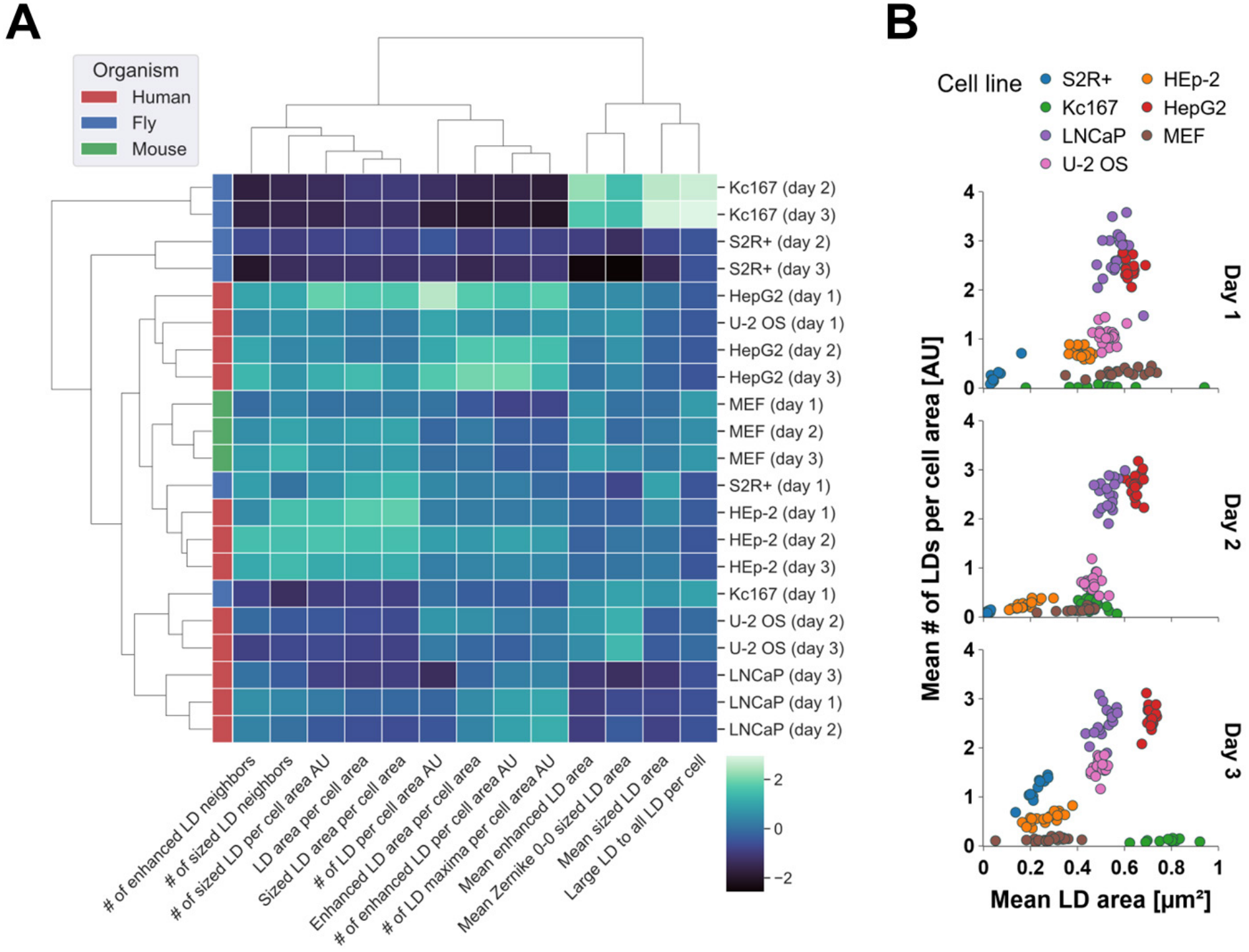
Differentiation of LD phenotypes based on HCMA data. **A**, Selected LD phenotype features (x-axis) from the characteristics size uniformity, size range, clustering ability and lipid storage capacity were clustered as z-scores according to their similarity per cell line (y-axis) after feeding with OA (200 μM) for one, two or three days. **B**, Plotting two informative LD features without data transformation and clustering (even at basal levels) revealed distinct clusters per cell line during all three study time points. While the x-axis feature was an indicator for the individual LD size, the y-axis was an indicator for the number of LDs (normalized to cell area for comparability across cell lines).

### Differential LD phenotypes manifest in less than five hours after FA addition

To investigate how fast lipid droplets form in the studied cell lines after addition of fatty acids and when the specific phenotype manifests itself, time series of living cells were subsequently recorded for a period of up to 18 hours from all cell lines (Fig. 4A, B). BODIPY493/503 was used to label LDs, but no further dye was used to avoid cytotoxic effects during repeated live-cell microscopy. After 30 minutes of incubation time (T) with OA 200 µM, only small, dispersed lipid droplets were observable in any of the examined cell lines (Suppl. Fig. 3). The response time upon addition of already OA 100 μM was remarkably short in some cell lines, such as S2R+, Kc167 and HEp-2, in terms of immediate increase in size of individual LDs, and response was accelerated with doubled concentration (OA 200 µM) (Fig. 4A). In other cell lines with increased intrinsic lipid storage capacities, such as HepG2, LNCaP and U-2 OS, short-term reaction in size was not prominent compared to LDs at basal conditions (control) (Fig. 4A). Nevertheless, these cell lines showed a distinct response in terms of LD number and clustering as indicated by number of nearby LD neighbors especially at higher concentrations of 200 µM OA within the first 5 hours of incubation (Fig. 4B). In these first 5 hours of incubation major phenotypic changes were observed that resulted in formation of LD clusters in S2R+ cells and first large, isolated LDs in Kc167 cells. At the same time in mammalian cell lines, single LD clusters were also detectable, which increased significantly up to 10 hours of incubation time (Fig. 4A, B, Suppl. Fig. 3). Although the LD phenotype showed afterwards little change in the acquired images, a slight decrease in fluorescence intensity of BODIPY493/503 was observed over time in Kc167 and HepG2 cells (Suppl. Fig. 3). While fluorescence intensity of BODIPY493/503 is typically increasing as LDs arise or grow, this was unexpectedly not the case for Kc167 and HepG2 cells which affected the threshold-based LD detection over time (Fig. 4A, B). Quantifying BODIPY493/503 intensity by image, we saw that most cell lines, particularly S2R+, HEp-2 and U-2 OS, showed a significant increase in fluorescence intensity throughout the duration of the experiment, as would be expected with an increase in lipid droplet area over time (Fig. 4C). In contrast, in Kc167 and HepG2 cells BODIPY493/503 intensity increased considerably at first (approx. up to 5 hours) but then dropped rapidly with all tested OA concentrations and even at basal conditions (control) (Fig. 4C), without affecting LD size or growth (Suppl. Fig. 3). Interestingly, this occurs within the same time frame in both cell lines, despite their different origins and significant differences in LD phenotype. The other cell lines did not show this decrease in intensity over time, regardless of concentration. Yet clear differences could be seen here as well. While U-2 OS cells showed the strongest relative response in BODIPY493/503 fluorescence intensity (+139% with OA 200 µM), in particular HEp-2 and S2R+ cells showed a similar intensity profile with nearly hyperbolic curves at higher OA concentrations of 200 and 400 μM. LNCaP cells showed a similar curve shape, albeit much weaker in their relative response. In contrast, an almost linear intensity increase is observed with MEF cells. While the biological reason for these differences in BODIPY493/503 intensity is currently unknown, this suggests that for some cell lines, differential thresholding is necessary to allow for changing BODIPY493/503 intensity during HCMA live-cell observations longer than 5 hours.

**Figure 4:**
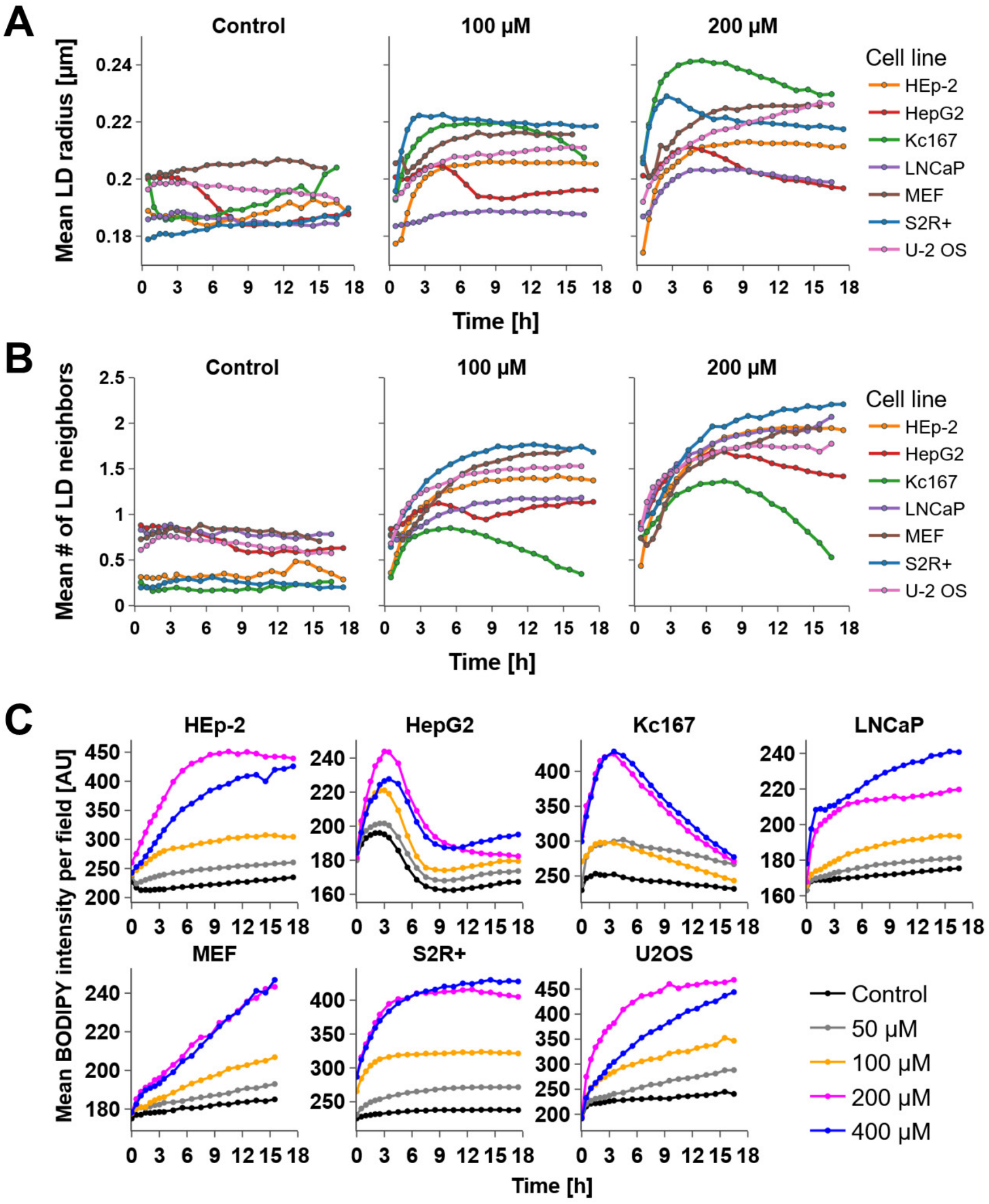
Quantification of early lipid droplet formation with OA feeding. **A**, **B,** Aggregated image data from the early lipid droplet formation assay for cells fed with OA (100 and 200 μM) and control (-FA, +EtOH 0.2 %). Most significant changes in mean LD radius (**A**) and LD number, indicated by the number (#) of nearby LD neighbors (distance up to 0.75 μm) (**B**) happened within the first five hours or earlier. Image data from 3 fields per fly and 4 fields per mammalian cell line from biological triplicates. **C**, BODIPY493/503 intensity profile per field during early lipid droplet formation assay with OA for each tested concentration and control (-FA, +EtOH 0.2 %).

### Quantification of nucleus-associated LDs (naLDs) in multiple mammalian cell lines

During visual confirmation of imaging results, we often noticed the presence of LDs in the nuclear region or being close to the nuclear envelope in several cell lines. Indeed, while cytoplasmic, endoplasmic reticulum-attached LDs are usually investigated, there is also evidence that nuclear LDs exist and could be relevant for specific metabolic pathways and cellular functions (37–39). We therefore used our HCMA workflow to assess their presence in mammalian cell lines, since potential LDs in insect cell nuclei tended to be at the resolution limit of our screening microscope. Nucleus-associated LDs (naLDs) were observed in 20 to 60% of all cells in almost any of the examined mammalian cell lines even at baseline, with increasing number of naLDs when treated with FAs (Fig. 5A, B). NaLDs were also stable for at least three days (Fig. 5B). They were particularly prominent in U-2 OS, LNCaP and HepG2 cells. In some cases, even several, clustered lipid droplets were located within the nucleus and formed a cavity in which the nuclear lipid droplets were located (Fig. 5C). This observation is in line with previous reports about lipid droplets located in nuclear envelope invaginations resp. tunnels (40). By additional inspection of OA-treated cells using confocal microscopy for improved three-dimensional resolution, we evaluated that the majority of naLDs is either perinuclear or encapsulated inside the nuclear region (Fig. 5D). We conclude that nucleus-associated LDs are present in at least a subpopulation of cells from multiple mammalian cell lines, even without lipotoxic stress, while nucleoplasmic LDs are rather rare and need further analysis.

**Figure 5:**
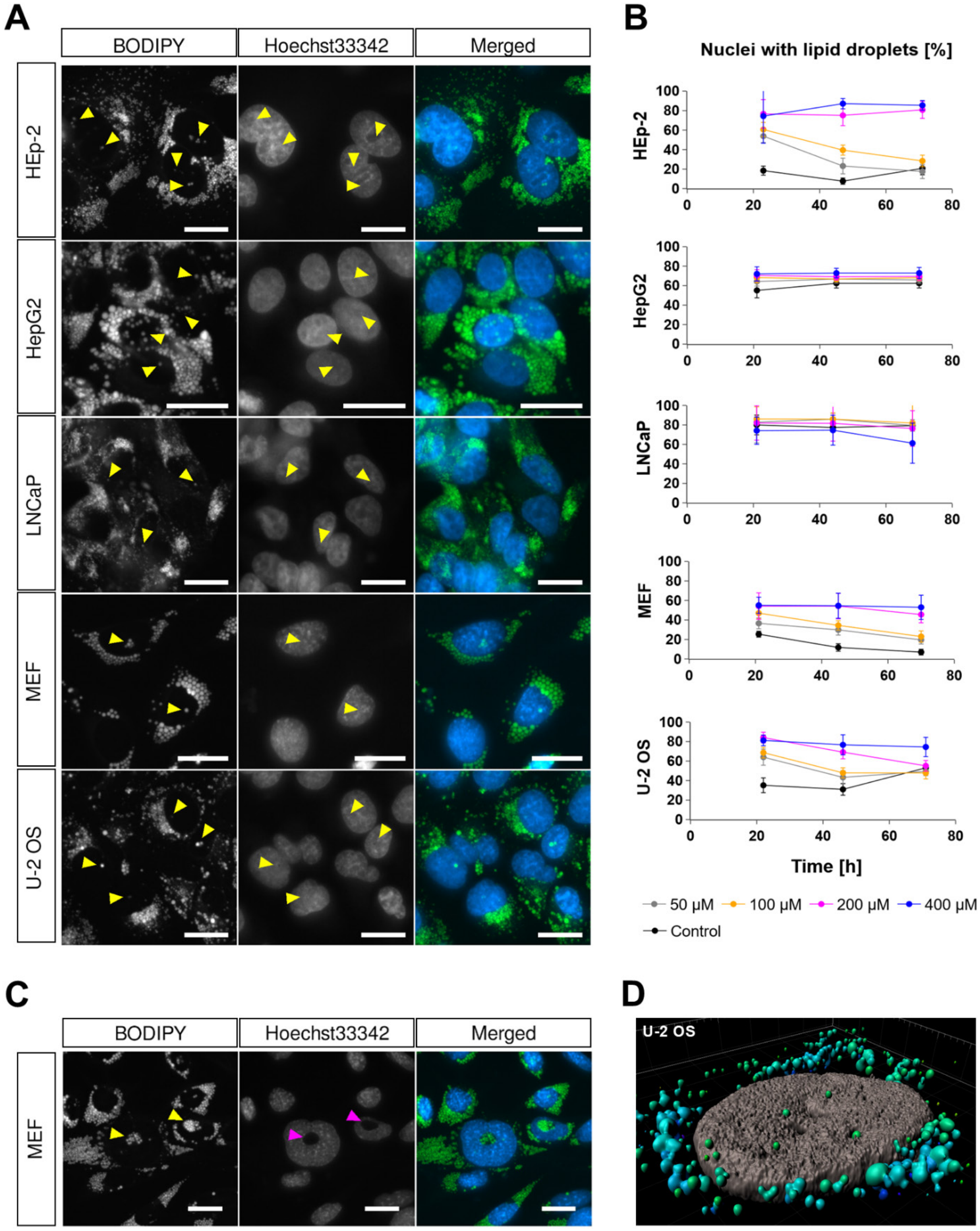
Presence of nucleus-associated lipid droplets (naLDs) in mammalian cell lines. **A**, Examples of naLDs in five different mammalian cell lines after feeding with OA 200 μM for two days (MEF) or one day (all other shown cell lines). Yellow arrows highlight naLDs. Merged images show BODIPY493/503 (green) and Hoechst33342 (blue). Scale bar = 20 μm. **B**, Quantification of naLDs after OA feeding in five mammalian cell lines cells. The degree of occurrence of naLDs depended on cell type and increased with OA concentration. **C**, Example of MEF cells with clustered naLDs (yellow arrows), being trapped in nuclear holes (magenta arrows). Merged images show BODIPY493/503 (green) and Hoechst33342 (blue). Scale bar = 20 μm. **D**, Exemplary U-2 OS cell with naLDs after OA feeding reconstructed in 3D (nucleus in grey; LD in blue to green, based on the mean BODIPY493/503 intensity ranging from low to high) from a deconvolved z-stack captured at a Leica Stellaris 8 confocal microscope.

### Comparison of lipid species-dependent lipotoxicity

Lipid overload occurs in multiple pathological conditions, caused by over-accumulation of LDs as a result of unhealthy eating habits or genetic diseases (41). It has been linked to reduced viability and cell death in multiple cell types, including adipocytes (42), pancreatic beta cells (43, 44) and hepatocytes (45), in part through lipid metabolites such as sphingolipids (46, 47). Nonetheless, comparison of studies on the ability of FA to induce cell death is limited due to different treatment periods (7, 8), as well as effects of different FA solvents (9). Therefore, we used our workflow to simultaneously assess the ability of PA, SA, OA, LA and 1:1 OA/PA mix to reduce cell viability at multiple concentrations at multiple time points over 3 days in all seven cell lines. We used multiple parameters (number of cells, confluency, mitochondrial area per cell area, TMRE intensity per cell area, nuclear area per cell area, and nucleus compactness) to assess cellular viability. Our HCMA demonstrated that FA-induced cytotoxicity was dependent on lipid species, cell type, and lipid contact time (Fig. 6A, B and Suppl. Fig. 4A, B). While low concentrations (50 and 100 μM) of exogenous fatty acids initially led to intracellular storage as lipid droplets, these usually were metabolized or otherwise reduced after three days at the latest. In contrast, treatment with 200 µM and 400 µM FA was usually more toxic as indicated by obvious effects like lower mean cell number, confluency and mitochondrial membrane potential but also subtle and early signs of lipotoxicity like changes in nucleus compactness. Unexpectedly, treatment with the unsaturated LA was the most toxic FA when compared to saturated PA, saturated SA, monounsaturated OA and the OP mix (Fig. 6A, B and Suppl. Fig. 4A), with 200 µM already strongly reducing viability in 5 of 7 cell lines. Mixing OA and PA in a 1:1 ratio (OP) revealed in some cases compensatory effects at equimolar concentrations in terms of confluency (Suppl. Fig. 4B). Interestingly, compensatory effects were observed in both directions, from OA to PA and vice versa. In LNCaP cells, for example, the mixture reduced negative effects of OA, while in S2R+ cells the mixture reduced negative effects of PA. In both cases, however, the accumulative feeding (OA 200 μM + PA 200 μM = OP 400 μM) led to significantly reduced confluency, as expected with increasing total FA concentration. Instead, in HEp-2 cells the mixture, not only at equimolar concentration but also accumulative affected the confluency less than each single fatty acid by itself (Fig. 6A). Furthermore, there were clear differences between cell lines, with HepG2 and Kc167 cells showing less lipotoxic effects from unsaturated FAs, while LNCaP, U-2 OS, and MEF cells were more resistant to lipotoxicity from saturated FAs (Fig. 6A). In addition to toxicity, there were differences in the ability of cell lines to overcome FA toxicity. In detail, time-lapse live cell microscopy revealed that although many cells died due to treatment with OA, there were also cells that survived these conditions and then continued to proliferate. This could be observed particularly clearly in U-2 OS cells but also in MEF cells and led to a corresponding inflection point in the quantification of the confluency over time (Suppl. Fig. 5A, B; OA 200 and 400 µM). In contrast, the same cells fed with high concentrations of LA remained at initial confluency or below for the time of the experiment and do not recover (Suppl. Fig. 5B). The mechanism underlying this cell-to-cell heterogeneity has to be determined but could be in part due to subtle mutations occurring in single clones in cell lines, different cell cycle stages or stochastic uptake of FAs due to different numbers of surrounding cells.

**Figure 6:**
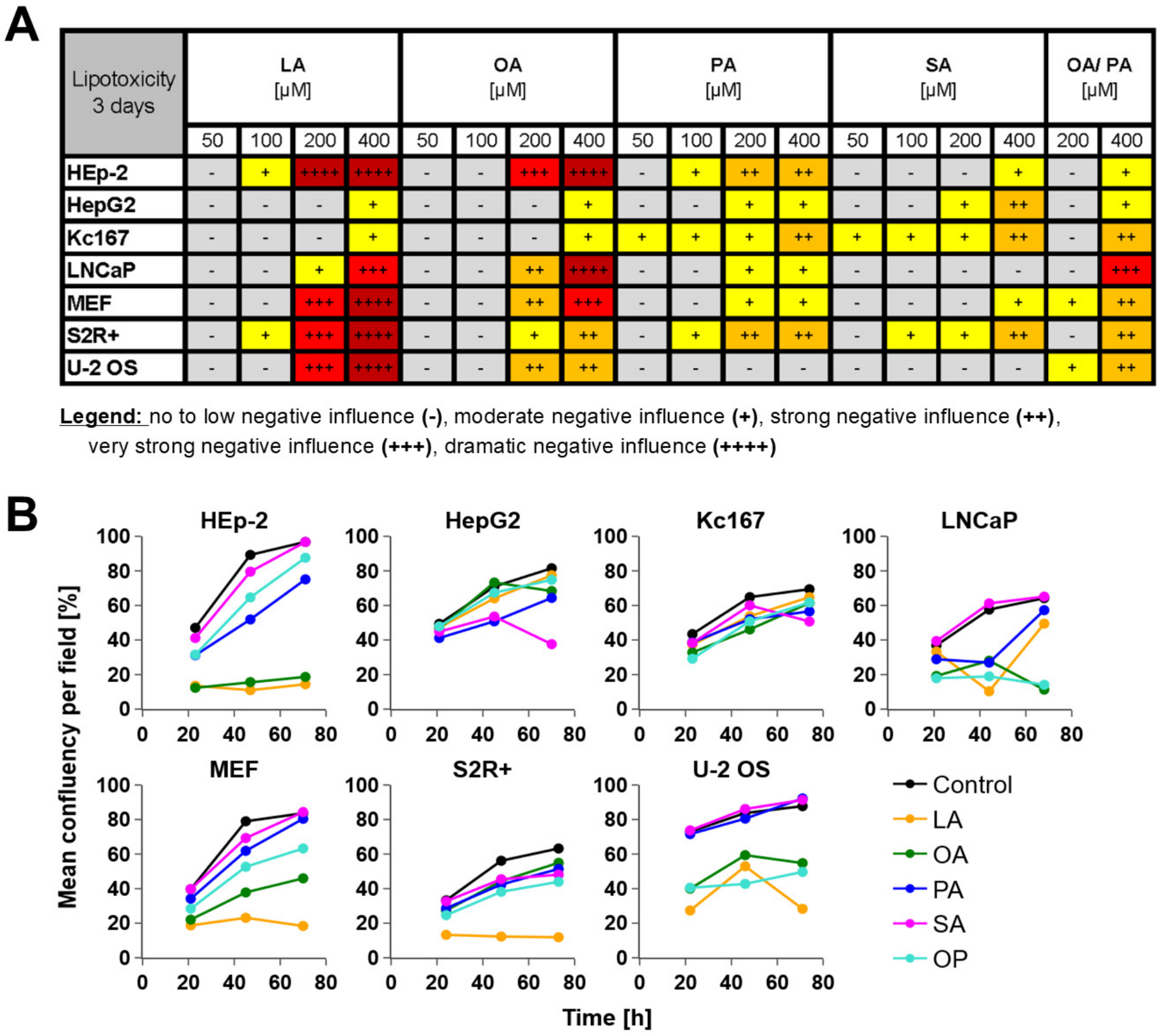
Quantification of lipid species-dependent lipotoxicity. **A**, Lipotoxic effects were evaluated by the following features compared to control: number of cells, confluency, mitochondrial area per cell area, TMRE intensity per cell area, nuclear area per cell area, nucleus compactness. (-), no to low negative influence; (+), moderate negative influence; (++), strong negative influence; (+++), very strong negative influence; (++++), dramatic negative influence. **B**, Mean confluency per FA at 400 μM concentration. Most FA showed a pronounced lipotoxic effect above 200 µM compared to control (-FA, +EtOH 0.2 %).

### Saturation of FA influences LD formation kinetics and distribution of large LDs

Although saturated FAs showed moderate degrees of lipotoxicity in most examined cell lines, it was surprising that unsaturated FAs exhibited a stronger cell response. Therefore, the question arose whether the different FAs lead to the presence of the same number, size or distribution of LDs or whether there are differences that could explain the observed differences in lipotoxicity. Using our HCMA, it quickly became apparent that the applied FAs showed a different profile over time with regard to the formation of LDs. While the unsaturated FAs tended to elicit a very strong, immediate increase in total cellular LD area even at low concentrations within a day (Fig. 7A), the total LD area increased much more slowly with the saturated FAs (Fig. 7A, B). This effect was observed across all cell lines. Hence, the number of lipid droplets formed over time was related to the degree of saturation and possibly to the associated membrane permeability and uptake, as LA elicited overall the largest LD stores after one day of incubation, followed by OA, and finally the two saturated FAs PA and SA. While the connection between saturation and LD area was universal, it is clear that each individual cell line´s response to the same FA was very different, e.g. HepG2 cells increased LD area over time with saturated FAs, whereas MEF cells showed little lipid droplet formation throughout the same time frame, when fed the same FA (Fig. 7B).

**Figure 7:**
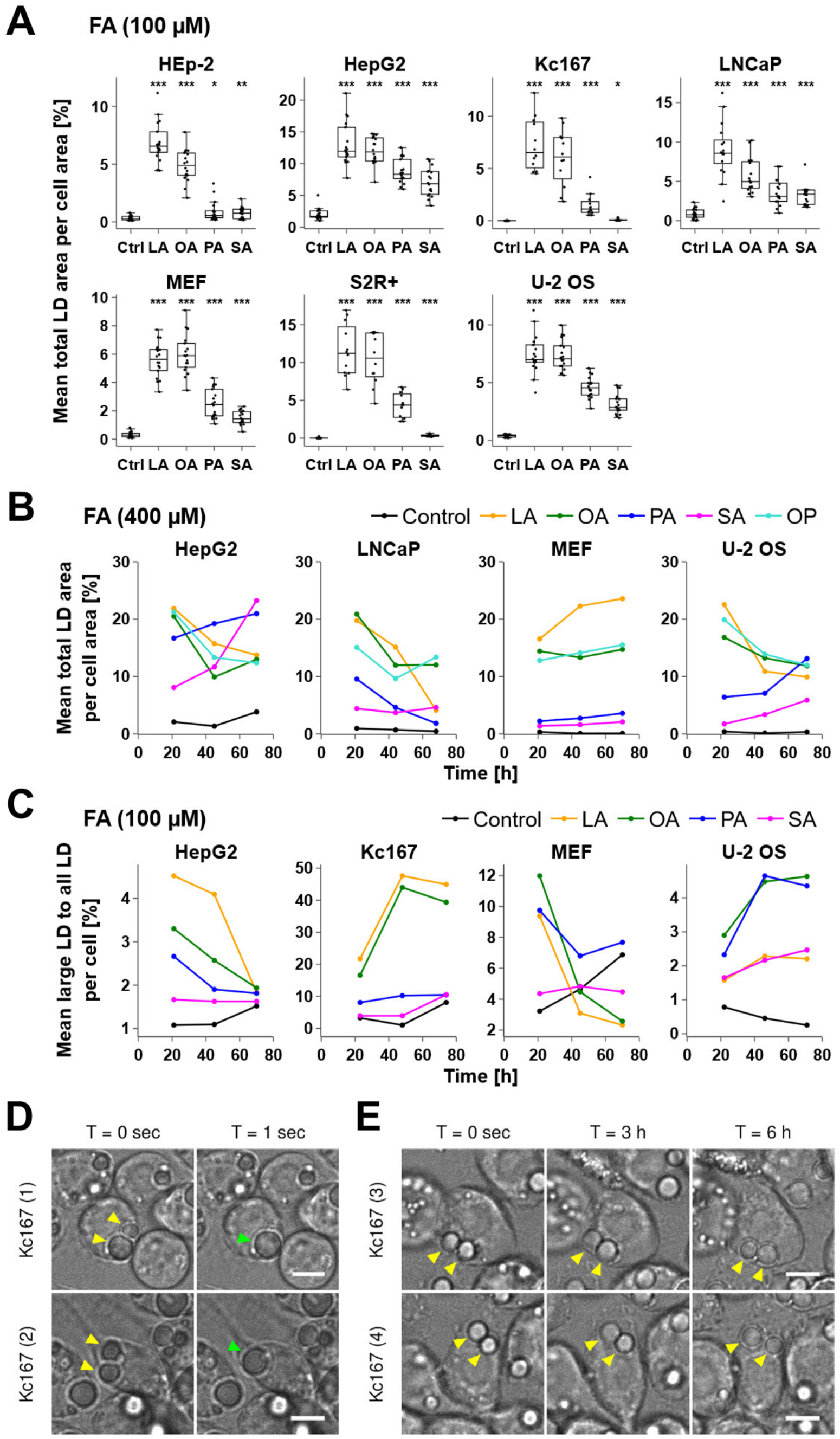
Saturation of FA influences LD formation kinetics and distribution of large LDs. **A**, Mean total LD area per cell area after one day of incubation (21-24 hours) with various fatty acids (100 μM) or control (Ctrl ≙ -FA, +EtOH 0.2 %). Unsaturated FA led to a higher mean LD area in comparison to saturated FA. **B**, Individual FA (LA, OA, PA, SA) as well as the OA-PA 1:1 mixture (OP) progressed differently in terms of total mean LD area per cell area, which was most prominent at the highest tested concentration of 400 μM. Single-cell data aggregated per field (4 fields per fly and 6 fields per mammalian cell line from biological triplicates). Cells identified as dead were not considered. **C**, Different fatty acids (LA, OA, PA, SA) differed by the mean proportion of large LD (spherical diameter ≥ 1.5 μm) to all LD per cell. These differences were already visible at low concentrations of 100 μM. Single-cell data aggregated per field (4 fields per fly and 6 fields per mammalian cell line from biological triplicates) compared to control (-FA, +EtOH 0.2 %). Cells identified as dead were not considered. **D+E**, Two exemplary coalescence events (D) in Kc167 cells within less than one second (yellow arrows before and green arrow after event) and two exemplary Kc167 cells with adjacent LDs (E) (yellow arrows) but not coalescing within 6 hours of observation time observed after feeding with OA (400 μM) in a label- and EtOH-free setup at a Zeiss Spinning Disc microscope. Scale bar = 5 μm.

In addition to the total cellular LD area, the different FA species could affect the morphology of individual LDs. Hence, we quantified the number of large LDs (spherical diameter ≥ 1.5 μm) as a percentage of all LDs. While e.g. in Kc167 cells large LDs were most common and predominantly formed when fed with unsaturated FAs, U-2 OS cells were characterized with more large LDs when fed with OA and PA, than with LA and SA (Fig. 7C). In Kc167 cells large LDs were shown to originate at least partially from fast (<1 sec) fusions of adjacent LDs (Fig. 7D) which is in line with previous studies

(48). These coalescence events were not induced by spatial proximity alone (Fig. 7E) and were most readily seen in Kc167 cells, so there may be a cell line specific trigger mechanism in addition to regular LD growth. In HepG2 cells, LD distribution after 1 day was specific for each FA, but similar after three days of incubation. In MEFs cells on the other hand, the proportion of large LDs decreased with treatment of unsaturated FAs and increased over time with saturated FAs. Thus, there appear to be significant differences in the variability of LD size distribution between cell lines in terms of specific or preferential uptake and/or metabolism of FA species.

### Lipid droplet phenotypes depend on the exogenous fatty acid in S2R+ cells

Since toxicity of each FA was cell line-, concentration- and duration-dependent, we next asked if each FA led to different LD phenotypes, reflected in LD size distribution or spatial arrangement, going beyond cell-to-cell heterogeneity (49, 50). We concentrated on cell lines showing strong clustering or high numbers of large LDs and compared specific LD features based on single-cell data, but also by dimensionality reduction. However, due to overall cell-to-cell heterogeneity and the different LD formation profiles, the overall variance was high, hence many differences were not substantial and did not necessarily imply a different LD phenotype. In contrast, we observed striking FA-dependent LD phenotypes when assessing S2R+ cells. S2R+ cells fed with OA demonstrated distinct clusters of lipid droplets arranged in the shape of a "cap" and composed of rather small LDs with average diameters between 0.3 to 0.6 µm (Fig. 8A, B and Suppl. Fig. 6A). When these LDs formed, they were dispersed inside the cell for a short time (<4 h) before clustering. Over 16 hours, the number of clusters decreased to two to three per cell, while the size of the clusters continuously increased (Suppl. Fig. 6A). In contrast, when fed with PA, LDs were clearly more dispersed throughout the maximum studied period of three days (Suppl. Fig. 6B). Therefore, even at high PA concentrations, significantly more LD accumulations were observed than with OA, but these accumulations were smaller due to reduced clustering occurrence. In addition, the average size of individual lipid droplets was increased when fed with PA compared to OA (Suppl. Fig. 6A), which was confirmed with higher resolution by confocal microscopy (Fig. 8B). When PA and OA were mixed in a 1:1 ratio (OP) and fed to the cells, a hybrid phenotype was produced that combined characteristics of both fatty acid preparations (Fig. 8B).

**Figure 8:**
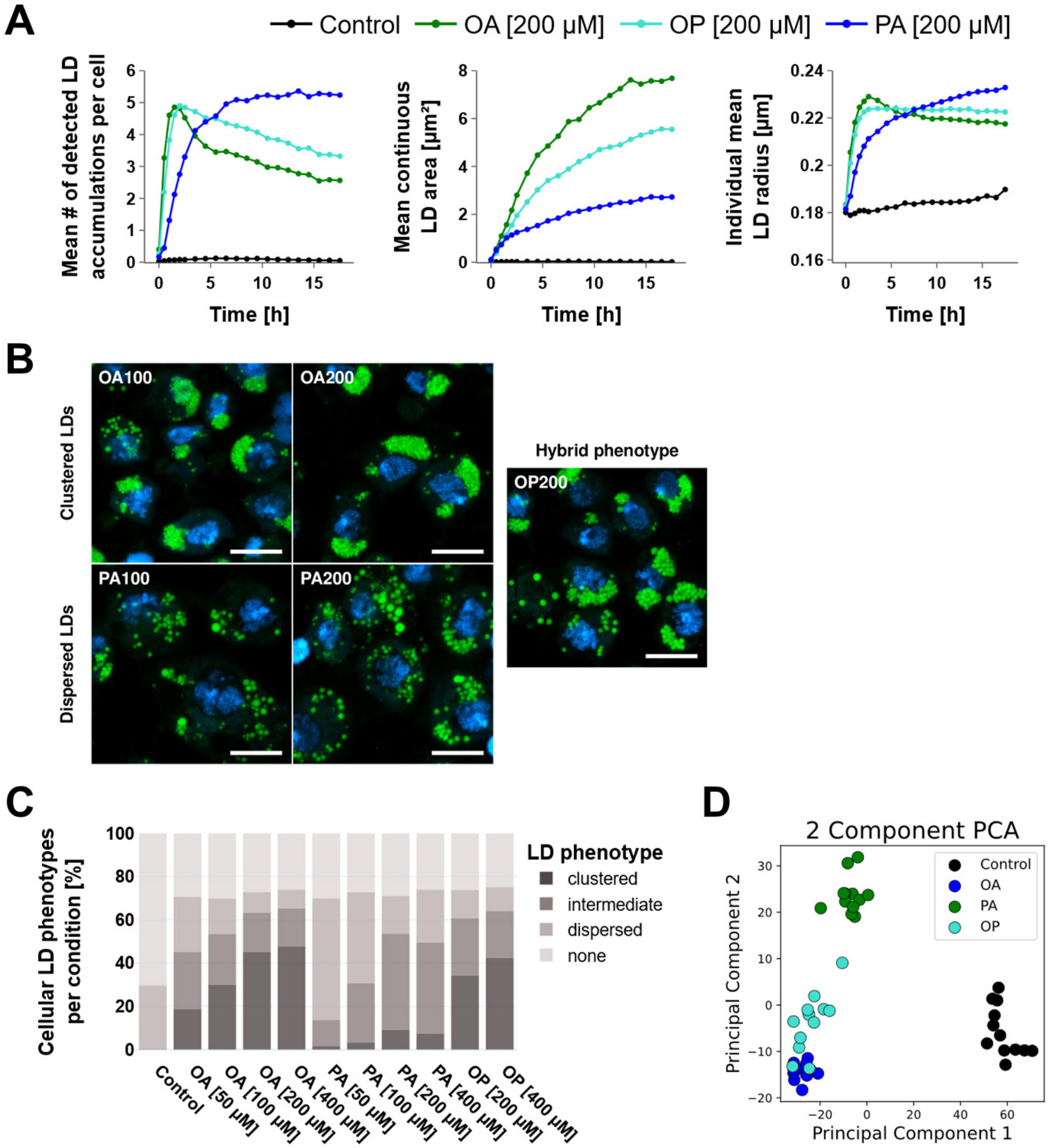
Quantification of LD phenotypes in S2R+ cells by machine learning. **A**, Several LD-specific characteristics of S2R+ cells differ over time depending on the FA supplied. **B**, Confocal images of S2R+ cells fed during the LD formation assay with 100 or 200 μM of either OA, PA or OA/PA-mixture 1:1 (OP) for 17 hours. Both FAs showed distinct concentration-dependent phenotypes. While OA has a clustered phenotype with small LDs, PA induced rather dispersed LDs with on average larger LDs in diameter. The mixture of both FAs led to a hybrid phenotype with rather clustered LDs that were larger in size than when treated with OA. LDs were marked by BODIPY493/503 (green) and nuclei by Hoechst33342 (blue). Representative images are shown as maximum intensity projections (MIPs) from 11-19 slices. Scale bar = 10 μm. **C**, Distribution of cellular LD phenotypes per FA condition quantified by CPA classification (RFC, accuracy 92 %). **D**, Image-based dimensionality reduction with PCA of S2R+ cells treated with 400 µM of OA, OA, or 1:1 OA/PA mixture. Data included all extracted features such as cell area, confluency, nucleus compactness, and mitochondrial area.

To corroborate our data, we used machine learning to quantify these dispersion phenotypes by classification of single-cell data, performed with CellProfiler Analyst (CPA) and random forest classifier (RFC) (Fig. 8C). While up to 48% of cells showed a clustered LD phenotype when fed with OA, only up to 9% showed clustering of LDs when fed with PA. Feeding the mixture of both FAs (OP) resulted in additive effects compared to the individual equimolar components’ influence, thus clustered LD remained the predominant phenotype (Fig. 8C). In the principal component analysis (PCA), in addition to LD phenotype, all extracted features related to cell morphology, nucleus, and mitochondria were included, as these also differ to some extent. The PCA analysis confirmed differences between control, PA- and OA-fed cells, with OP-treated cells showing a distinct phenotype with higher degree of similarity to OA-fed cells along PC1/PC2 (Fig. 8D). Compared to S2R+ cells, the other examined cell lines do not show such a striking difference in LD phenotype in response to different feeding conditions, but it cannot be ruled out that more subtle differences may also exist in other cell lines, which require further analysis.

## Discussion

We report here a new HCMA workflow, purely based on open-source tools, amenable to screen LDs in multiple living cell lines in parallel at different time points. This workflow is suitable for mammalian and fly cells and includes time-lapse and label-free microscopy. The three key assays – 3-day lipid storage, early lipid droplet formation and label-free cell viability – provide a wide range of complementary information to characterize cellular LD diversification. These assays were successfully applied to cells of different organisms (human, mouse, fly), maintained under different cell culture conditions. The underlying CellProfiler image analysis pipeline required minor adjustments between cell lines and respective plates (e.g. expected cell size for Cellpose segmentation or thresholds for intensity-based segmentation of BODIPY493/503 signal). This allows for generation of homogeneous and comparable data sets between cell lines and experiments. The differences in LD phenotypes shown between cell types, different fatty acids, and concentrations highlight the influence of these factors and the complexity of cellular lipid metabolism. The presented exemplary dataset emphasizes the importance of a careful selection and validation of model systems for drug screenings and study of lipid metabolism. By usage of open-source tools for image analysis and data processing the workflow can be applied to image data from any other microscope with similar resolution. Thus, in contrast to many commercial solutions, the barrier to entry this workflow is low because no cost-intensive software licenses are required.

We used our HCMA workflow to interrogate early lipid droplet formation. Already within 30 minutes of incubation with fatty acids, formation of LDs in the cytoplasm was microscopically observed. Cell line-specific phenotypes were clearly formed within the first five hours and further enhanced in mammalian cells up to ten hours after addition. With continued feeding, more LDs formed or the existing LDs grew in size, but the characteristic phenotypes did no longer change. The fact that single, large LDs can be forced to appear under FA overloading conditions was observed in multiple cell lines, but natural formation of large LDs seemed to occur only in a few cell lines such as HepG2 and Kc167. Larger LDs increased in number with FA concentration in most cell lines, suggesting that this is either a mechanism to reduce lipotoxicity or is biophysically favoured by spatial proximity. However, even in a FA overloading situation with spatially close LDs, in some cell lines almost no large LDs were formed (e.g. LNCaP), therefore spatial proximity alone cannot be decisive. Also, during the recorded time series of living Kc167 cells, LDs were observed in close proximity for hours that did not fuse but separated again. Whether the cell lines, that do not form large LDs at all, lack necessary surface proteins required for LD fusions remains to be determined. The heterogeneous coating of individual lipid droplets within a cell (51) could explain why in case of Kc167 cells, some LDs fused while others did not. According to previous reports on the biophysics of LDs, the intrinsic curvature of the membrane monolayer plays a major role in the fusion decision (in particular, the surface tension and line tension of the coalescence intermediate) (48).

Another critical observation during the early lipid droplet formation assays was that the BODIPY493/503 fluorescence intensity decreased, independent from acquisition bleaching, in the two cell lines Kc167 and HepG2, while all other cell lines with the same image acquisition settings demonstrated a continuous or hyperbolic increase in BODIPY493/503 intensity over time. These two cell lines were the ones in this study with the largest LDs and especially the HepG2 cells are “high-turnover” cells. Lipid droplets are not static entities but rather undergo continuous growth and degradation (50). It is conceivable that the lipid metabolism of these two cell lines is faster and metabolizes the BODIPY493/503 dye, thereby inactivating it. However, the decrease of BODIPY intensity occurs independently of lipid droplet growth also in unfed control cells. Thus, it is probably not a specific degradation within the LDs, but rather underlies general metabolic processes within the cell, perhaps in combination with an efficient multi drug resistance transport system. The detailed mechanism for this finding remains to be determined. Nonetheless, this observation underlines the need for additional, careful visual confirmation of HCMA data-derived phenotypes.

Our HCMA workflow also allowed us to systematically address the effects of saturation of FA on lipotoxicity across a wide range of cell lines with live imaging, which goes beyond studies analyzing single cell lines (52) or only after fixation (53–56). By observing many living cells over time, dynamic processes such as adaptation to lipotoxic conditions can be followed. Measuring the mitochondrial membrane potential allows for better differentiation between living and dead cells, thereby yielding more robust data than with fixed cells, since the LD phenotype changes during cell death. Lipotoxicity was strongest with LA, which was surprising due to the widely (but not universally) reported negative effect of saturated FAs (especially PA) and positive effects of unsaturated FA (especially OA) on cellular viability (57–61). This observation may be related to FA-specific differences in transport and metabolic kinetics, which could be decisive for how well a cell can cope with incoming fatty acids under conditions of overload (62). In addition, we suspect that the diverse methods of solubilisation of FAs, often also in combination with coupling to bovine serum albumin (BSA) of various purity grades (63), are in part underlying the sometimes opposite findings in the literature, as well as the likely genetically diverse cell lines used for analysis worldwide. Since there is good evidence that FA induce dysfunctional metabolism and lipotoxicity through various lipid metabolites including diacylglycerols and sphingolipids (46, 64–66), investigating the lipidome of cells upon LA treatment could clarify the mechanisms involved herein. Similarly, we cannot rule out the notion that cell-cell or tissue-tissue communication is able to influence the cellular/tissue response to lipid overload *in vivo*, e.g. through microRNAs (67) or neuronal innervation (68). Since cell lines are more prone to mutations, systematic assessments of lipotoxicity in primary cells, applying a robust HCMA workflow like presented here, are urgently needed.

There are also limitations to our HCMA workflow. All experiments had a maximum duration of three days (max. 74 hours). Especially within the first 12 hours, lipid droplets are sometimes still very small, close to the resolution limit of automated microscopy systems, especially with air immersion objectives. However, independent of resolution limits, in particular the CellProfiler image analysis pipeline proved to be suitable for the analysis of early lipid droplet stages or for cell lines with constant lipid droplet morphology over time. Further adjustments to make the presented pipeline suitable for long-term studies (weeks) as well as for cells with very small LDs are possible. Another limitation of the assays arises from the live cell imaging itself. For intensity-based thresholding to be meaningful over an entire plate, the acquisition of a plate must be as fast as possible to ensure that longer incubation times of dyes do not lead to differences in intensity or cause cell damage. This automatically limits the number of acquired planes, which prevents appropriate 3D analyses, including, e.g., precise localization of nucleus-associated LDs. 3D-analyses are especially important with Kc167 cells that form large, single LDs that are detected quite differently with only one focal plane, depending on where they are spatially located inside the cell. While this could be overcome using fixation, information about viability would be lost and there is clear evidence that fixation alters and affects cell morphology, limiting readouts of cellular features (69, 70). Furthermore, label-free cell viability assays depend on excellent transmitted light contrast. The application of digital phase contrast in fly cells was superior to the application in mammalian cells, especially when reaching confluent monolayers over time. Therefore, for analysis of the challenging mammalian datasets, pixel classification based on machine learning was applied to the brightfield images to quantify confluency over time. It is likely that a more elaborated, sophisticated deep-learning solution or a customized Cellpose model are required to achieve reliable cell and LD segmentation of the acquired brightfield images to enable fully label-free, cell-based analyses. In combination with shorter time intervals and single-cell tracking, it might be possible to gain further insights into FA-dependent LD dynamics, while still reaching high sample numbers for best comparability of cellular conditions. Focussing on a label-free setup would further avoid possible bleaching of BODIPY493/503. While acquisition bleaching of BODIPY493/503 was not observed using our screening setup due to appropriate imaging conditions, we have noticed strong bleaching with other setups and use cases, such as prolonged 3D acquisitions at confocal laser scanning microscopes. Thus, fluorescence imaging conditions should be tested extensively before performing HCMA. Finally, while we have validated our HCMA workflow using treatment with four unique lipid species, a variety of very diverse cell lines from three species and multiple tissues, it is always advisable that HCMA results are in addition confirmed using visual inspection and additional stainings, especially in the case of extreme LD phenotypes from rarely used cell lines, to identify rare events on the one hand, but also to exclude artifacts, induced by inappropriate experimental conditions.

In conclusion, our HCMA workflow enabled the systematic comparison of live cells as well as cell-based analysis of the diversity of cellular LD phenotypes. Our understanding of intra- and intercellular LD diversity is still in its infancy, while some reports already demonstrated physiological relevance (71, 72), and different aspects of LD diversification have been described as reviewed e.g. in (50, 73). Yet, many details are still unknown. Techniques such as the HCMA workflow described herein, solely based on open source software tolls, will hopefully stimulate more studies to be carried with similar goals and thus, will allow the in-depth analysis of LD diversification as well as the identification of required factors by the combination with functional screening techniques.

## Data Availability Statement

Raw imaging data from this study and all other relevant information are available from A.B.H. and M. B. upon reasonable request.

## Acknowledgments

We thank Prof. J. Hegemann, Prof J. Adjaye and Prof. T. Klein for providing multiple cell lines. Computational infrastructure and support were provided by the Centre for Information and Media Technology at Heinrich Heine University Düsseldorf. Acquisition of the Revvity Operetta CLS high-content screening microscope was funded by the German Research Foundation (DFG-INST 208/60-1 FUGG). This study was supported in part by the German Diabetes Center (DDZ), which is funded by the Ministry of Culture and Science of the State of North Rhine-Westfalia (MKW NRW), the German Federal Ministry of Health (BMG), and by a grant of the Federal Ministry for Research (BMBF) to the German Center for Diabetes Research (DZD e.V.). The funding sources had no role in study design, data collection, data analysis, data interpretation, or writing of the report.

## Author Contributions (CrediT author statement)

**A.B.H.:** conceptualization (equal), methodology (equal), investigation (lead), formal analysis (lead), data curation, validation (lead), writing-original draft, writing-review and editing (equal), visualization (lead)

**S.H.:** methodology (supporting), validation (supporting), writing-review and editing (equal), visualization (supporting)

**G.B.:** investigation (supporting)

**B-F.B.:** writing-review and editing (equal)

**S.W-P.:** writing-review and editing (equal), resources, funding acquisition, supervision

**M.B.:** conceptualization (equal), methodology (equal), validation (supporting), writing-review and editing (supporting), resources, funding acquisition, supervision

## References

1. Welte MA. Expanding roles for lipid droplets. Curr Biol. 2015;25(11):R470–81.

2. Pafili K, Roden M. Nonalcoholic fatty liver disease (NAFLD) from pathogenesis to treatment concepts in humans. Mol Metab. 2021;50:101122.

3. Senkal CE, Salama MF, Snider AJ, Allopenna JJ, Rana NA, Koller A, et al. Ceramide Is Metabolized to Acylceramide and Stored in Lipid Droplets. Cell Metab. 2017;25(3):686–97.

4. Preuss C, Jelenik T, Bodis K, Mussig K, Burkart V, Szendroedi J, et al. A New Targeted Lipidomics Approach Reveals Lipid Droplets in Liver, Muscle and Heart as a Repository for Diacylglycerol and Ceramide Species in Non-Alcoholic Fatty Liver. Cells. 2019;8(3).

5. den Brok MH, Raaijmakers TK, Collado-Camps E, Adema GJ. Lipid Droplets as Immune Modulators in Myeloid Cells. Trends Immunol. 2018;39(5):380–92.

6. Tadepalle N, Rugarli EI. Lipid Droplets in the Pathogenesis of Hereditary Spastic Paraplegia. Front Mol Biosci. 2021;8:673977.

7. Liu HY, Collins QF, Xiong Y, Moukdar F, Lupo EG, Jr., Liu Z, et al. Prolonged treatment of primary hepatocytes with oleate induces insulin resistance through p38 mitogen-activated protein kinase. J Biol Chem. 2007;282(19):14205–12.

8. Gao D, Griffiths HR, Bailey CJ. Oleate protects against palmitate-induced insulin resistance in L6 myotubes. Br J Nutr. 2009;102(11):1557–63.

9. Oliveira AF, Cunha DA, Ladriere L, Igoillo-Esteve M, Bugliani M, Marchetti P, et al. In vitro use of free fatty acids bound to albumin: A comparison of protocols. Biotechniques. 2015;58(5):228–33.

10. Echalier G, Ohanessian A. Isolation, in tissue culture, of Drosophila melangaster cell lines. Comptes rendus hebdomadaires des seances de l’Academie des sciences Serie D: Sciences naturelles. 1969;268(13):1771–3.

11. Drusenheimer N, Migdal B, Jäckel S, Tveriakhina L, Scheider K, Schulz K, et al. The Mammalian Orthologs of Drosophila Lgd, CC2D1A and CC2D1B, Function in the Endocytic Pathway, but Their Individual Loss of Function Does Not Affect Notch Signalling. PLoS genetics. 2015;11(12):e1005749.

12. Schneider I. Cell lines derived from late embryonic stages of Drosophila melanogaster. Journal of embryology and experimental morphology. 1972;27(2):353–65.

13. Yanagawa S, Lee JS, Ishimoto A. Identification and characterization of a novel line of Drosophila Schneider S2 cells that respond to wingless signaling. The Journal of biological chemistry. 1998;273(48):32353–9.

14. Ponten J, Saksela E. Two established in vitro cell lines from human mesenchymal tumours. Int J Cancer. 1967;2(5):434–47.

15. Stringer C, Wang T, Michaelos M, Pachitariu M. Cellpose: a generalist algorithm for cellular segmentation. Nat Methods. 2021;18(1):100–6.

16. Stirling DR, Swain-Bowden MJ, Lucas AM, Carpenter AE, Cimini BA, Goodman A. CellProfiler 4: improvements in speed, utility and usability. BMC Bioinformatics. 2021;22(1):433.

17. Dao D, Fraser AN, Hung J, Ljosa V, Singh S, Carpenter AE. CellProfiler Analyst: interactive data exploration, analysis and classification of large biological image sets. Bioinformatics. 2016;32(20):3210–2.

18. Berg S, Kutra D, Kroeger T, Straehle CN, Kausler BX, Haubold C, et al. ilastik: interactive machine learning for (bio)image analysis. Nat Methods. 2019;16(12):1226–32.

19. Berthold MR, Cebron N, Dill F, Di Fatta G, Gabriel TR, Georg F, et al. Knime: The Konstanz Information Miner. SIGKDD Explor Newsl. 2009;11:26–31.

20. Li S, Besson S, Blackburn C, Carroll M, Ferguson RK, Flynn H, et al. Metadata management for high content screening in OMERO. Methods. 2016;96:27–32.

21. Kluyver T, Ragan-Kelley B, Pérez F, Granger B, Bussonnier M, Frederic J, et al. Jupyter Notebooks -- a publishing format for reproducible computational workflows. Positioning and Power in Academic Publishing: Players, Agents and Agendas IOS Press. 2016:87–90.

22. Harris CR, Millman KJ, van der Walt SJ, Gommers R, Virtanen P, Cournapeau D, et al. Array programming with NumPy. Nature. 2020;585(7825):357–62.

23. Hunter JD. Matplotlib: A 2D graphics environment. Computing in Science & Engineering. 2007;9:90–5.

24. Inc. PT. Collaborative data science. Montreal, QC: Plotly Technologies Inc.; 2015 Available from: https://plot.ly.

25. Pedregosa F, Varoquaux G, Gramfort A, Michel V, Thirion B, Grisel O, et al. Scikit-learn: Machine Learning in Python. Journal of Machine Learning Research. 2011;12:2825–30.

26. Virtanen P, Gommers R, Oliphant TE, Haberland M, Reddy T, Cournapeau D, et al. SciPy 1.0: fundamental algorithms for scientific computing in Python. Nat Methods. 2020;17(3):261–72.

27. Waskom ML. seaborn: statistical data visualization. JOSS. 2021;6:3021.

28. Beller M, Sztalryd C, Southall N, Bell M, Jackle H, Auld DS, et al. COPI complex is a regulator of lipid homeostasis. PLoS Biol. 2008;6(11):e292.

29. Guo Y, Walther TC, Rao M, Stuurman N, Goshima G, Terayama K, et al. Functional genomic screen reveals genes involved in lipid-droplet formation and utilization. Nature. 2008;453(7195):657–61.

30. Bobulescu IA. Renal lipid metabolism and lipotoxicity. Curr Opin Nephrol Hypertens. 2010;19(4):393–402.

31. Nguyen P, Leray V, Diez M, Serisier S, Le Bloc’h J, Siliart B, et al. Liver lipid metabolism. J Anim Physiol Anim Nutr (Berl). 2008;92(3):272–83.

32. Tian L, Yu X. Lipid metabolism disorders and bone dysfunction--interrelated and mutually regulated (review). Mol Med Rep. 2015;12(1):783–94.

33. Ferguson D, Blenden M, Hutson I, Du Y, Harris CA. Mouse Embryonic Fibroblasts Protect ob/ob Mice From Obesity and Metabolic Complications. Endocrinology. 2018;159(9):3275–86.

34. Qiu B, Simon MC. BODIPY 493/503 Staining of Neutral Lipid Droplets for Microscopy and Quantification by Flow Cytometry. Bio Protoc. 2016;6(17).

35. Crowley LC, Christensen ME, Waterhouse NJ. Measuring Mitochondrial Transmembrane Potential by TMRE Staining. Cold Spring Harb Protoc. 2016;2016(12).

36. Wilkinson MD, Dumontier M, Aalbersberg IJ, Appleton G, Axton M, Baak A, et al. The FAIR Guiding Principles for scientific data management and stewardship. Sci Data. 2016;3:160018.

37. Fujimoto T. Nuclear lipid droplets how are they different from their cytoplasmic siblings? J Cell Sci. 2022;135(5).

38. Palikaras K, Tavernarakis N. Nuclear lipid droplets: a novel regulator of nuclear homeostasis and ageing. Aging (Albany NY). 2024;16(22):13436–41.

39. Imai N, Ohsaki Y, Cheng J, Zhang J, Mizuno F, Tanaka T, et al. Distinct features of two lipid droplets types in cell nuclei from patients with liver diseases. Sci Rep. 2023;13(1):6851.

40. Szkalisity A, Vanharanta L, Saito H, Voros C, Li S, Isomaki A, et al. Nuclear envelope-associated lipid droplets are enriched in cholesteryl esters and increase during inflammatory signaling. EMBO J. 2025;44(10):2774–802.

41. Krahmer N, Farese RV, Walther TC. Balancing the fat: lipid droplets and human disease. EMBO molecular medicine. 2013;5(7):973–83.

42. Kusminski CM, Shetty S, Orci L, Unger RH, Scherer PE. Diabetes and apoptosis: lipotoxicity. Apoptosis. 2009;14(12):1484–95.

43. Uhlemeyer C, Muller N, Griess K, Wessel C, Schlegel C, Kuboth J, et al. ATM and P53 differentially regulate pancreatic beta cell survival in Ins1E cells. PLoS One. 2020;15(8):e0237669.

44. Lupi R, Dotta F, Marselli L, Del Guerra S, Masini M, Santangelo C, et al. Prolonged exposure to free fatty acids has cytostatic and pro-apoptotic effects on human pancreatic islets: evidence that beta-cell death is caspase mediated, partially dependent on ceramide pathway, and Bcl-2 regulated. Diabetes. 2002;51(5):1437–42.

45. Venkatesan N, Doskey LC, Malhi H. The Role of Endoplasmic Reticulum in Lipotoxicity during Metabolic Dysfunction-Associated Steatotic Liver Disease (MASLD) Pathogenesis. Am J Pathol. 2023;193(12):1887–99.

46. Voss J, Hornemann T, Belgardt BF. Impact of Nutrition on Sphingolipid-Regulated Physiology: A Review. Mol Nutr Food Res. 2025:e70182.

47. Pilatova MB, Solarova Z, Mezencev R, Solar P. Ceramides and their roles in programmed cell death. Adv Med Sci. 2023;68(2):417–25.

48. Thiam AR, Farese RV, Jr., Walther TC. The biophysics and cell biology of lipid droplets. Nat Rev Mol Cell Biol. 2013;14(12):775–86.

49. Beller M, Herker E, Füllekrug J. Grease on-Perspectives in lipid droplet biology. Seminars in cell & developmental biology. 2020;108:94–101.

50. Thiam AR, Beller M. The why, when and how of lipid droplet diversity. Journal of cell science. 2017;130(2):315–24.

51. Barneda D, Christian M. Lipid droplet growth: regulation of a dynamic organelle. Current opinion in cell biology. 2017;47:9–15.

52. Campos V, Rappaz B, Kuttler F, Turcatti G, Naveiras O. High-throughput, nonperturbing quantification of lipid droplets with digital holographic microscopy. J Lipid Res. 2018;59(7):1301–10.

53. Bombrun M, Gao H, Ranefall P, Mejhert N, Arner P, Wahlby C. Quantitative high-content/high-throughput microscopy analysis of lipid droplets in subject-specific adipogenesis models. Cytometry A. 2017;91(11):1068–77.

54. Exner T, Beretta CA, Gao Q, Afting C, Romero-Brey I, Bartenschlager R, et al. Lipid droplet quantification based on iterative image processing. Journal of lipid research. 2019;60(7):1333–44.

55. McDonough PM, Ingermanson RS, Loy PA, Koon ED, Whittaker R, Laris CA, et al. Quantification of hormone sensitive lipase phosphorylation and colocalization with lipid droplets in murine 3T3L1 and human subcutaneous adipocytes via automated digital microscopy and high-content analysis. Assay and drug development technologies. 2011;9(3):262–80.

56. Adomshick V, Pu Y, Veiga-Lopez A. Automated lipid droplet quantification system for phenotypic analysis of adipocytes using CellProfiler. Toxicology mechanisms and methods. 2020;30(5):378–87.

57. Ricchi M, Odoardi MR, Carulli L, Anzivino C, Ballestri S, Pinetti A, et al. Differential effect of oleic and palmitic acid on lipid accumulation and apoptosis in cultured hepatocytes. J Gastroenterol Hepatol. 2009;24(5):830–40.

58. Palomer X, Pizarro-Delgado J, Barroso E, Vazquez-Carrera M. Palmitic and Oleic Acid: The Yin and Yang of Fatty Acids in Type 2 Diabetes Mellitus. Trends Endocrinol Metab. 2018;29(3):178–90.

59. Lee DM, Sevits KJ, Battson ML, Wei Y, Cox-York KA, Gentile CL. Monounsaturated fatty acids protect against palmitate-induced lipoapoptosis in human umbilical vein endothelial cells. PLoS One. 2019;14(12):e0226940.

60. Eynaudi A, Diaz-Castro F, Borquez JC, Bravo-Sagua R, Parra V, Troncoso R. Differential Effects of Oleic and Palmitic Acids on Lipid Droplet-Mitochondria Interaction in the Hepatic Cell Line HepG2. Front Nutr. 2021;8:775382.

61. Garcia-Ruiz I, Solis-Munoz P, Fernandez-Moreira D, Munoz-Yague T, Solis-Herruzo JA. In vitro treatment of HepG2 cells with saturated fatty acids reproduces mitochondrial dysfunction found in nonalcoholic steatohepatitis. Dis Model Mech. 2015;8(2):183–91.

62. Iglesias-Artola JM, Bohlig K, Schuhmann K, Cook KC, Lennartz HM, Schuhmacher M, et al. Quantitative imaging of lipid transport in mammalian cells. Nature. 2025;646(8084):474–82.

63. Nour A, Bruno C, Pamela AK, Alicia JK, Orian S. Cell culture models of fatty acid overload: Problems and solutions. Biochimica et Biophysica Acta (BBA) - Molecular and Cell Biology of Lipids. 2018;1863(2):143–51.

64. Turpin-Nolan SM, Bruning JC. The role of ceramides in metabolic disorders: when size and localization matters. Nat Rev Endocrinol. 2020;16(4):224–33.

65. Targher G, Corey KE, Byrne CD, Roden M. The complex link between NAFLD and type 2 diabetes mellitus - mechanisms and treatments. Nat Rev Gastroenterol Hepatol. 2021;18(9):599–612.

66. Griess K, Rieck M, Muller N, Karsai G, Hartwig S, Pelligra A, et al. Sphingolipid subtypes differentially control proinsulin processing and systemic glucose homeostasis. Nat Cell Biol. 2023;25(1):20–9.

67. Thomou T, Mori MA, Dreyfuss JM, Konishi M, Sakaguchi M, Wolfrum C, et al. Adipose-derived circulating miRNAs regulate gene expression in other tissues. Nature. 2017;542(7642):450–5.

68. Henschke S, Nolte H, Magoley J, Kleele T, Brandt C, Hausen AC, et al. Food perception promotes phosphorylation of MFFS131 and mitochondrial fragmentation in liver. Science. 2024;384(6694):438–46.

69. Tanaka KA, Suzuki KG, Shirai YM, Shibutani ST, Miyahara MS, Tsuboi H, et al. Membrane molecules mobile even after chemical fixation. Nat Methods. 2010;7(11):865–6.

70. Li Y, Almassalha LM, Chandler JE, Zhou X, Stypula-Cyrus YE, Hujsak KA, et al. The effects of chemical fixation on the cellular nanostructure. Exp Cell Res. 2017;358(2):253–9.

71. Herms A, Bosch M, Ariotti N, Reddy BJ, Fajardo A, Fernandez-Vidal A, et al. Cell-to-cell heterogeneity in lipid droplets suggests a mechanism to reduce lipotoxicity. Curr Biol. 2013;23(15):1489–96.

72. Lei X, Zhang W. Heterogeneity of Cardiomyocyte Lipid Droplets and Their Pathophysiological Implications in Cardiovascular Diseases. Cells. 2026;15(18).

73. Bohnert M. I did it my way: the origins of lipid droplet heterogeneity. Curr Opin Cell Biol. 2026;101:102665.

