## Supplementary Material for "Comparative quantification of cellular lipid droplets and lipotoxicity by open source live-cell high-content microscopy analysis (HCMA) in multiple cell lines"


**This PDF file includes:**

Figures S1 to S6

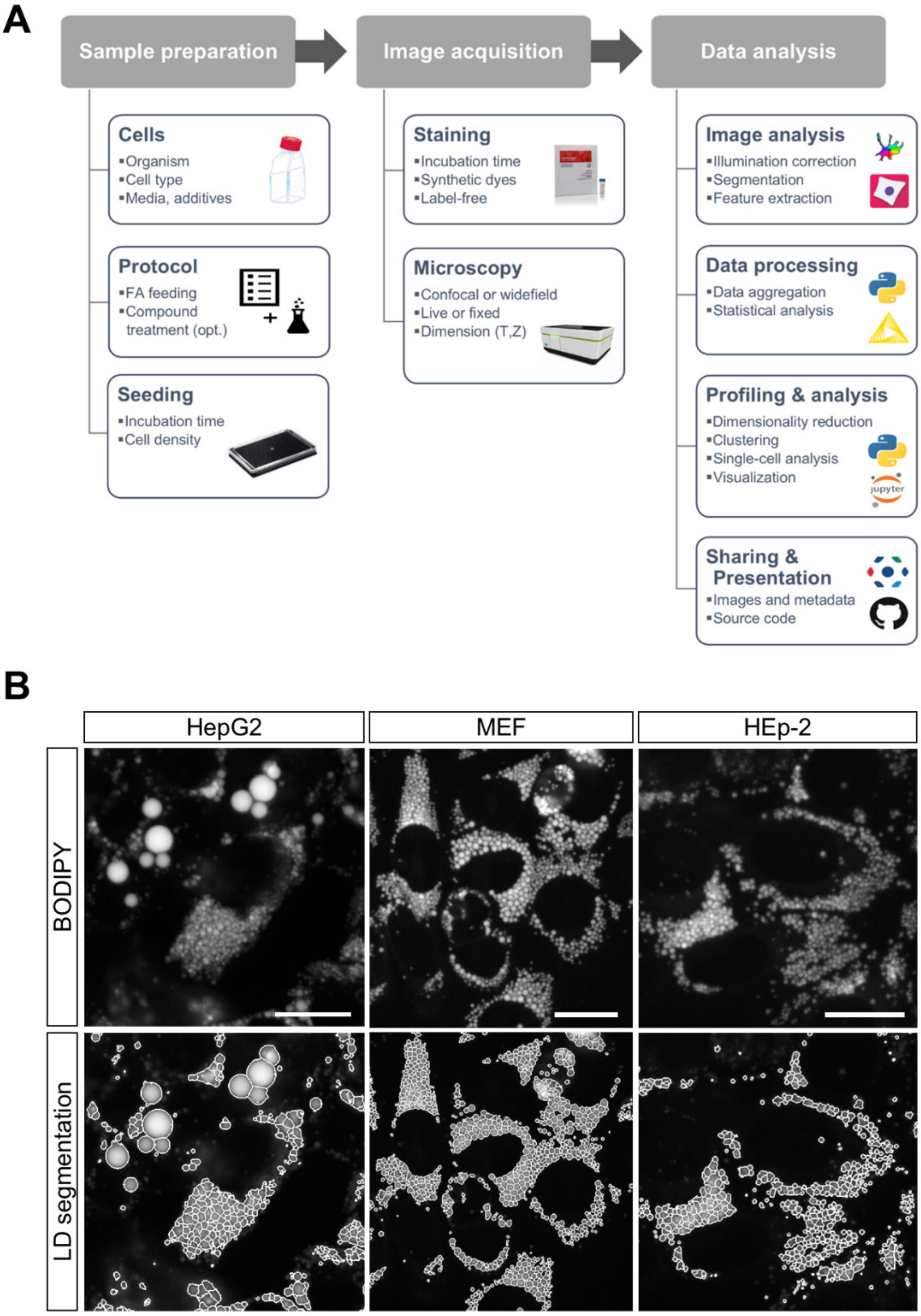


**Figure S1: Standardized HCMA workflow for the examination of lipid droplets (LD)**

**A**, Overview over main steps of HCMA workflow. **B**, Three examples of original BODIPY signal (top row) and corresponding LD segmentations (bottom row) from HepG2, MEF and HEp-2 cells. The image analysis pipeline handles LDs of different sizes and detects individual LDs within clusters of LDs. Scale bar = 20 μm.

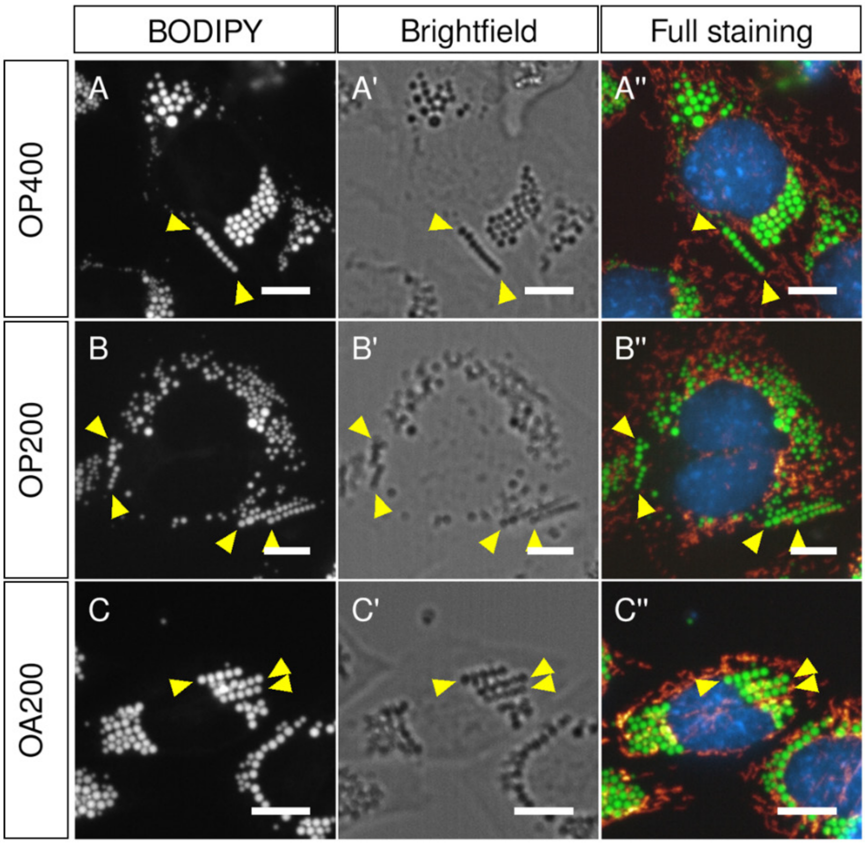


**Figure S2: Lipid droplet chains in MEF cells**

**A**, Examples of unusual spatial patterns found in MEF cells after two days of FA feeding. Several straight LD chains (yellow arrow) are shown from different feeding conditions. Lipid droplets are marked by BODIPY493/503 (green), nuclei by Hoechst33342 (blue) and mitochondria by TMRE (orange/ glow LUT, mitochondrial membrane potential). Scale bar = 10 μm.

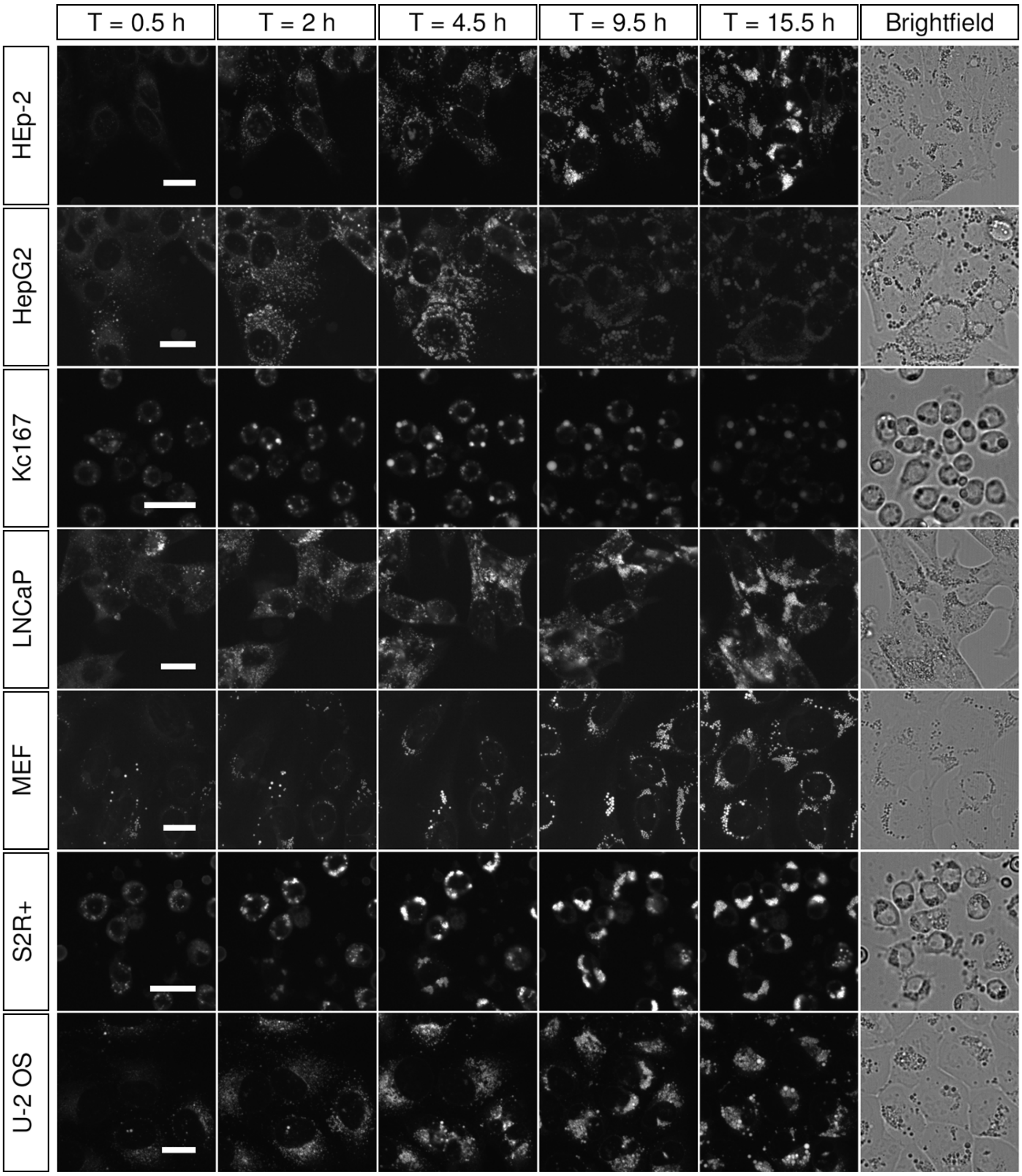


**Figure S3: Lipid droplet formation within 16 hours after OA addition**

**A**, Representative cells of all cell lines fed with OA (200 μM) for up to 16 hours. Fluorescence micrographs show the BODIPY493/503 signal which visualizes the formation of lipid droplets and the manifestation of cell line specific LD phenotypes. The time stamp (T) refers to the addition and incubation of OA and BODIPY. Contrast of BODIPY images is kept equal within one cell line related time series. The brightfield image shows the overall cell morphology at the last shown time point. Scale bar = 20 μm.

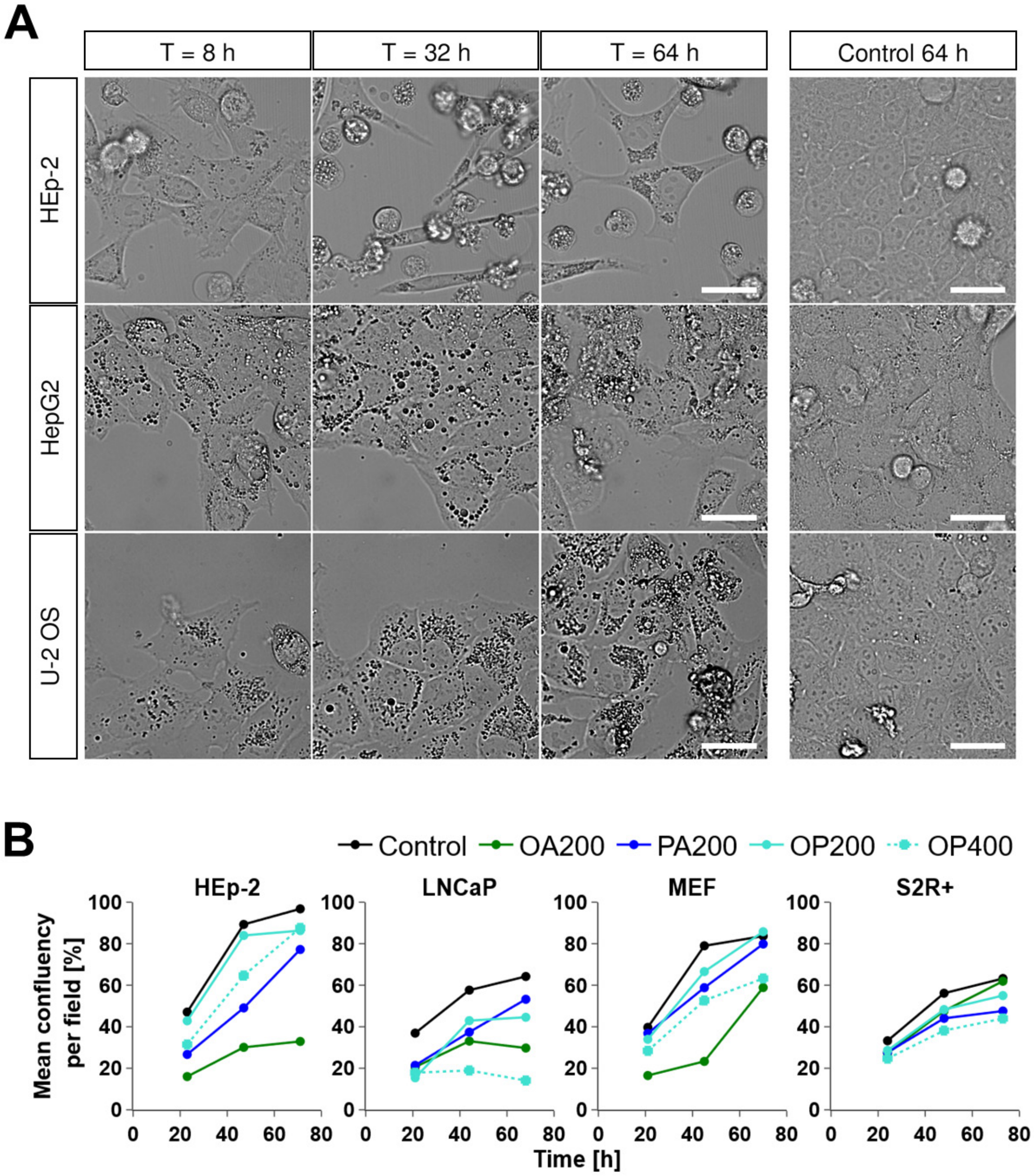


**Figure S4: Additional data on lipotoxicity analysis**

**A**, Brightfield micrographs from time-lapse, label-free microscopy of various human cell lines during feeding with high concentrations (400 μM) of linoleic acid. Lipids accumulated in LDs within several hours. Compared to control (-FA, +EtOH), the cell viability and proliferation was significantly impaired within 64 hours. Scale bar = 30 μm. **B**, Mean confluency per field of selected cell lines fed with OA (200 μM), PA (200 μM) and respective 1:1 mixture (OP, 200 and 400 μM) during the 3-day lipid storage assay in comparison to control (-FA, +EtOH 0.2 %). Image based aggregated data (4 fields per fly and 6 fields per mammalian cell line from biological triplicates).

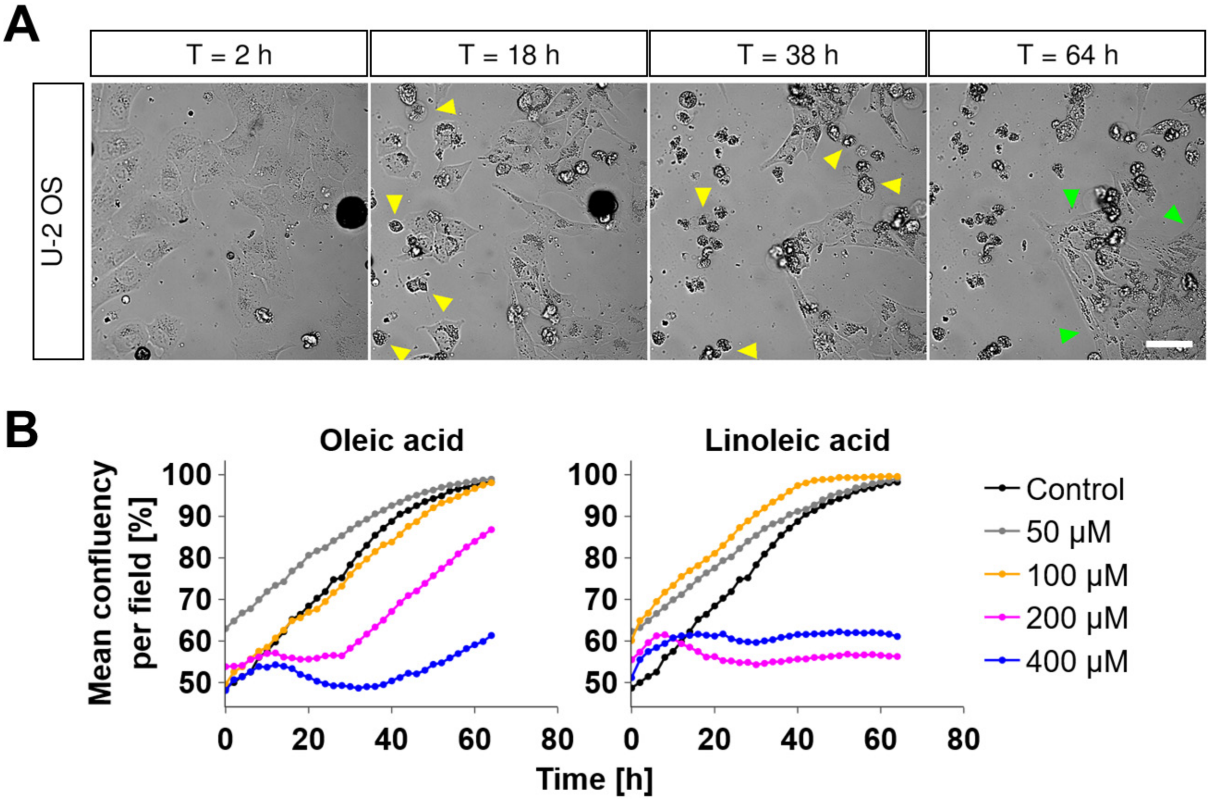


**Figure S5: Adaption to high concentrations of OA in U-2 OS cells and recovery of confluency**

**A**, Brightfield micrographs from time-lapse, label-free microscopy of U-2 OS cells during feeding with high concentrations (400 µM) of oleic acid. Lipids accumulated in LDs within several hours and led to cell death (examples highlighted with yellow arrows). Scale bar = 50 µm. **B**, After approx. 30 hours of adaptation phase, rising confluency could be observed again for 200 µM and 400 µM of oleic acid, which slowly led to a recovery of confluency (example area highlighted with green arrows in A). In contrast, cells fed with high concentrations of linoleic acid remained at initial confluency or below until the end of the experiment (64 hours). Image aggregated data from 4 fields per fly and 6 fields per mammalian cell line from biological triplicates.

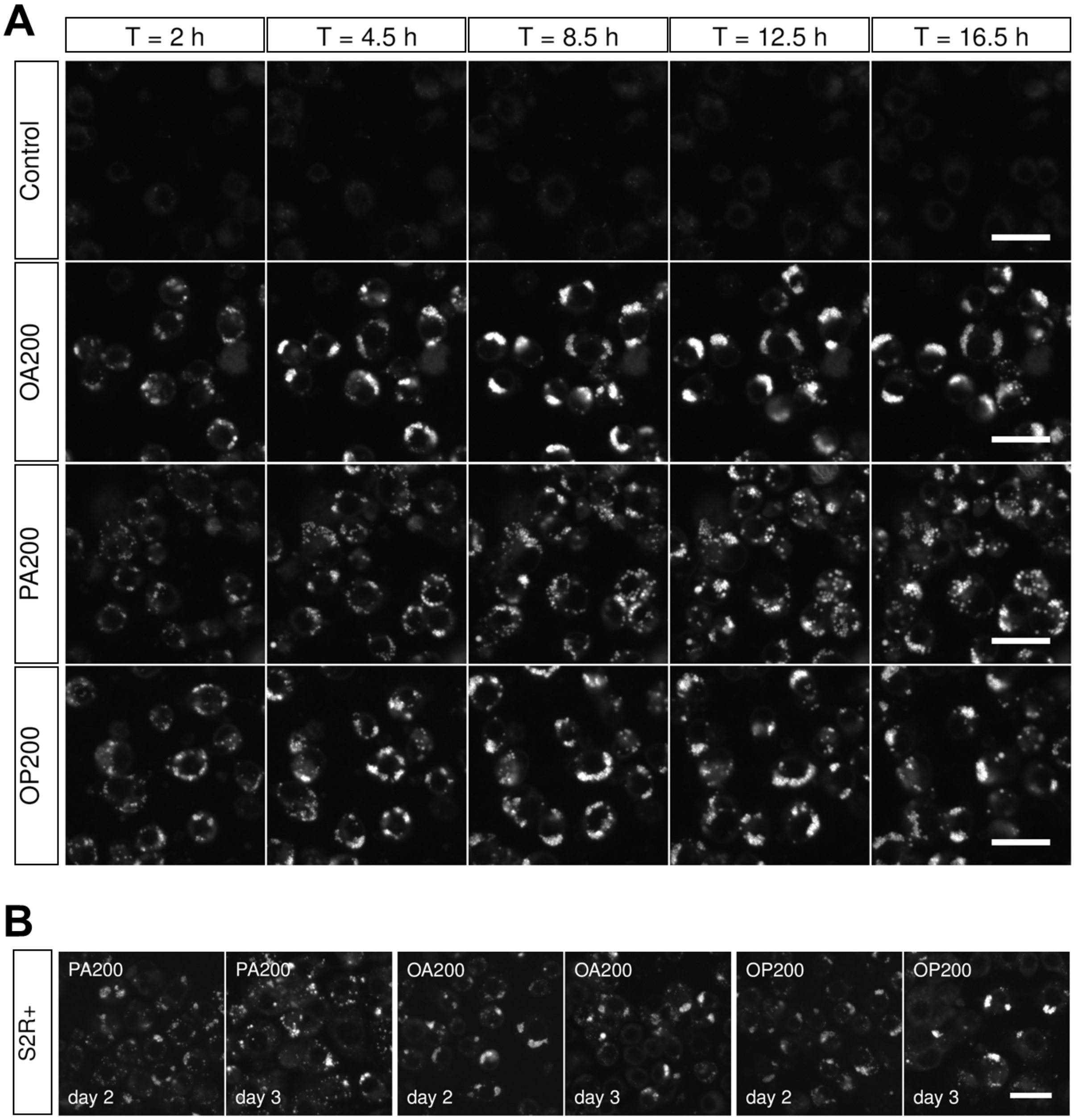



**Figure S6: LD distribution in S2R+ cells after incubation with different FAs**

**A+B**, S2R+ cells were fed with 200 μM of either OA, PA or OA/PA-mixture 1:1 (OP) for up to 17 hours (A) or for 2 or 3 days (B). The distribution and size of lipid droplets (marked by BODIPY493/503 in white) changes with the supplemented FA. Scale bar = 20 μm.
